# A mnemonic circuit links mating to fatherhood

**DOI:** 10.64898/2026.12.08.772378

**Authors:** Jie Yang, Swati Gupta, Yuan Cheng, Jiayu Chen, Cong Xiao, Marianna Liang, Hannah Mclaughlin, Ruoxuan Yang, Margina Chen, Giuseppina Di Salvo, Yuqi Yan, Ying Fang, Yulong Li, Guang-Wei Zhang, Ian Maze, George W. Huntley, Nan Yang, Herbert Zheng Wu

**Affiliations:** Nash Family Department of Neuroscience and Friedman Brain Institute, Icahn School of Medicine at Mount Sinai, New York, NY, USA; Institute for Regenerative Medicine and Alper Center for Neural Development and Regeneration, Icahn School of Medicine at Mount Sinai, New York, NY, USA; Department of Neurology, Icahn School of Medicine at Mount Sinai, New York, NY, USA; State Key Laboratory of Membrane Biology, School of Life Sciences, Peking University, Beijing, China; PKU-IDG/McGovern Institute for Brain Research, Peking University, Beijing, China; Peking-Tsinghua Center for Life Sciences, New Cornerstone Science Laboratory, Academy for Advanced Interdisciplinary Studies, Peking University, Beijing, China; Chinese Institute for Brain Research, Beijing, China; Beijing Institute for Brain Research, Chinese Academy of Medical Sciences & Peking Union Medical College, Beijing, China; Department of Neuroscience and Anatomy, School of Medicine, Virginia Commonwealth University, Richmond, VA, USA; Department of Pharmacological Sciences, Icahn School of Medicine at Mount Sinai, New York, NY, USA; Howard Hughes Medical Institute, Icahn School of Medicine at Mount Sinai, New York, NY, USA

## Abstract

A single mating experience enables a male mouse to switch from attacking pups to caring for them roughly three weeks later, without any subsequent contact with the mother or pups. How this transition is timed, in the absence of an obvious hormonal or direct sensory trigger, remains unresolved. We identified a mnemonic circuit that establishes this mating-triggered paternal transition. Ejaculation activates estrogen receptor beta-expressing neurons in the bed nucleus of the stria terminalis (BNST), previously linked to sexual satiety, which shifts the balance between pro-infanticide neurons in the BNST and pro-parenting neurons in the medial preoptic area toward the emergence of parental care. Substance P, a neuropeptide that promotes male sexual behavior, was released in the BNST during mating and, when paired with activation of these mating-responsive neurons, promoted the transition to paternal care. Remarkably, a few days of altered activity in these populations can block the transition in mated males, or produce parental care in males that have never mated, weeks after treatment has ended. Together, these findings reveal how a transient sexual experience leaves a lasting memory within a circuit, establishing a new behavioral state weeks later and preparing the animal for fatherhood.

## Introduction

A single mating experience profoundly transforms pup-directed behavior in male mice. Virgin males usually attack pups as an adaptive strategy that eliminates the offspring of competitors^1,2^. Yet two to three weeks after mating, most males exhibit robust paternal behavior, independent of continued female or pup exposure^3,4^. This delay closely matches the gestation period, so that paternal care becomes available precisely when a male’s own offspring are born. A transient reproductive event must therefore trigger a delayed change in the male brain, converting a single past experience into a timed change in behavioral state. How the nervous system accomplishes this, in the absence of the hormonal and sensory signals that accompany pregnancy and parturition in females, is a fundamental and unresolved problem in the neural control of social behavior.

The bed nucleus of the stria terminalis (BNST) and the medial preoptic area (MPOA) each contain molecularly defined populations that control male sexual behavior^5–7^, including neurons expressing substance P and its receptor that mediate copulation^8^ and estrogen receptor beta (*Esr2*)-expressing BNST neurons that signal sexual satiety^9^. These regions, together with the amygdala and other hypothalamic areas, also control pup-directed behavior^6,7,10–16^. Parental care in males is promoted by MPOA populations expressing galanin^17,18^, estrogen receptor alpha (*Esr1*)^19^, prolactin receptor^20,21^ and calcitonin receptor^22^, whereas pup-directed aggression is driven by Urocortin-3-expressing neurons in the perifornical area^23^ and *Esr1*-expressing neurons in the BNST^19^. MPOA and BNST populations, including the *Esr1*-expressing neurons in both regions, inhibit one another, and the balance between them adjudicates whether a male attacks or cares for pups^19,24^. Experience-dependent changes in these regions include altered responses to social cues^25,26^, synaptic and cell excitability changes^27,28^ and oxytocin and vasopressin signaling^29,30^. However, much of this work examined males with extended female or pup exposure. How a single mating encounter transforms the parental circuit weeks later remains unknown.

Here we identify a circuit that converts a single mating encounter into a delayed change in paternal behavior. Mating-responsive *Esr2*-expressing BNST neurons act through the antagonistic BNST and MPOA populations, tipping their balance toward parenting. Transient activity in this circuit changes behavior weeks after it ends, revealing how a brief reproductive event is timed in males to prepare for the birth of offspring.

## Results

### Mating induces a delayed shift toward parental care and recruits BNST^Esr2^ neurons

We begin by examining how a brief mating experience changes subsequent responses to pups. We allowed male mice to mate once, separated them immediately from the female after confirmed ejaculation, and tested independent cohorts 1, 7, 14, or 21 days later. At each time point, we compared mated males with age-matched unmated controls (Fig. 1a,b). Responses were classified as attack, ignore, or retrieve (Methods). The behavioral distributions did not differ detectably between mated and control males at days 1 or 7. By day 14, most mated males did not attack, although this comparison did not survive correction across the four time points. At day 21, only one out of 15 mated males attacked and almost half retrieved pups (Fig. 1b).

**Figure 1.**
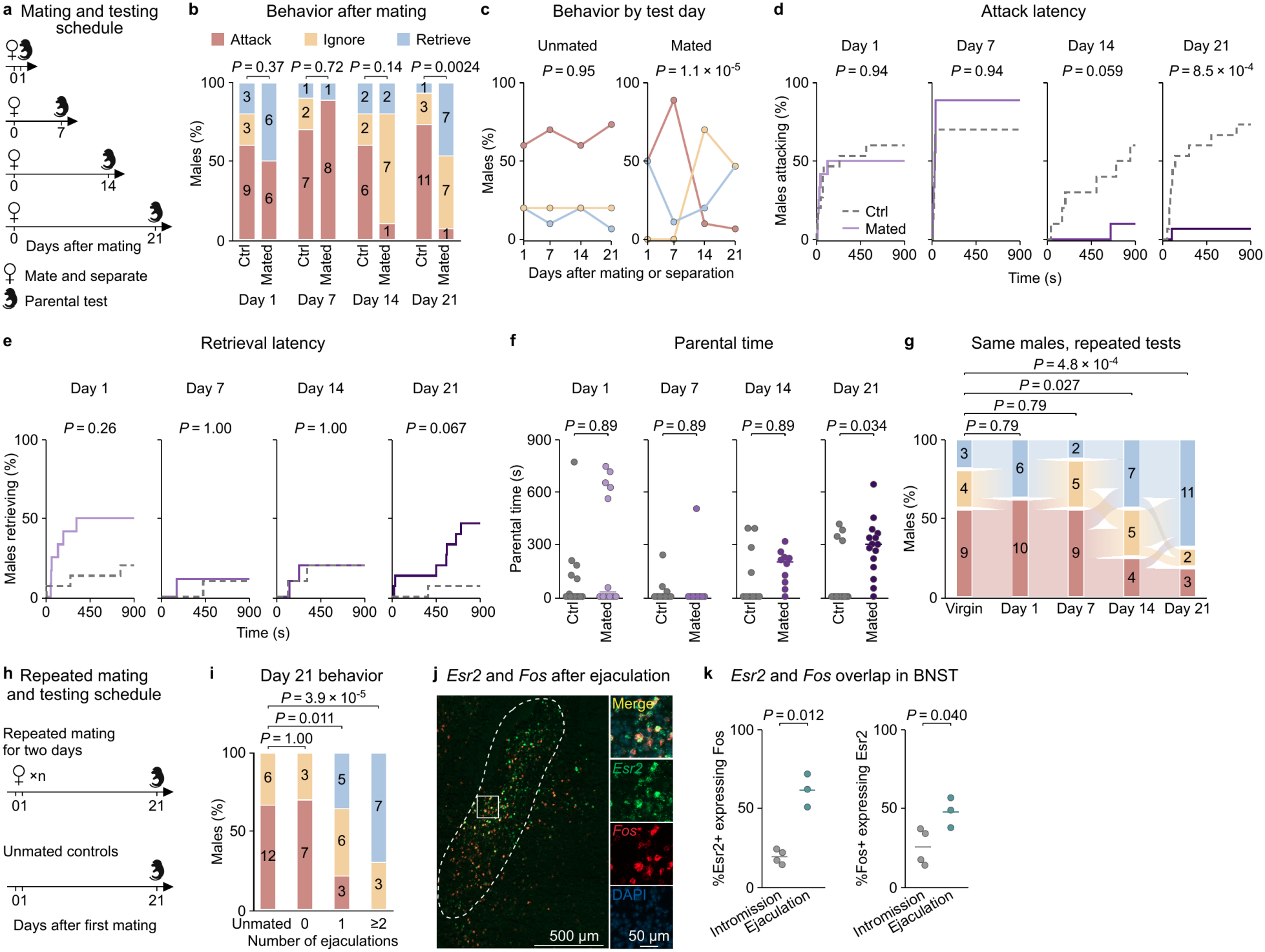
Mating induces a delayed transition to paternal behavior and recruits BNST^Esr2^ neurons. (a) Independent cohorts were tested 1, 7, 14 or 21 days after a single mating episode and immediate separation from the female; controls were housed individually without exposure to females. (b, c) Pup-directed behavior at each time point (b), replotted across time in c; each time point is an independent cohort with its control. Control/mated n = 15/12, 10/9, 10/10 and 15/15 at days 1, 7, 14 and 21, respectively; the same cohorts are shown in d–f. Numbers within bars in b, g and i indicate males in each category. (d, e) Cumulative percentages of males attacking (d) or retrieving the first pup (e) in the 15-min tests. Gray dashed curves, controls; purple curves, mated males. (f) Time spent grooming pups, crouching or pup-directed nest building during the 15-min test; attacking males were assigned zero. Dots indicate individual males; lines indicate medians. (g) Behavioral trajectories of 16 males tested before mating and on days 1, 7, 14 and 21. Ribbons connect outcomes in successive tests. Holm-adjusted *P* = 0.79, 0.79, 0.027 and 4.8 × 10^−4^ for days 1, 7, 14 and 21, respectively. (h, i) Repeated mating with successive females until sexual satiety on days 0 and 1 (h), followed by behavioral testing on day 21. Groups comprise unmated controls (n = 18), males exposed to females without ejaculation (n = 10), and males with 1 or ≥2 ejaculations (n = 14 and 10, respectively). (j) Representative RNAscope labeling of *Esr2* (green) and *Fos* (red), with DAPI (blue), in the BNSTpr 30 min after ejaculation. Dashed outline, BNSTpr. Scale bars, 500 μm (overview) and 50 μm (insets). (k) Percentages of Esr2^+^ cells expressing *Fos* (left) and Fos^+^ cells expressing *Esr2* (right), 30 min after three rounds of intromission without ejaculation or after ejaculation (n = 4 and 3 males, respectively). Dots indicate individual males; lines indicate means. Statistics: Fisher–Freeman–Halton exact tests for b, c and i; log-rank tests for d and e; Wilcoxon rank-sum tests for f; Friedman test with tie-corrected mean-rank comparisons against premating baseline for g; Welch t-tests for k. Holm correction was applied across four day-wise comparisons within each of b, d, e and f, four comparisons with premating baseline in g, and three comparisons with unmated controls in i. Panel c shows unadjusted omnibus tests across days within each group. Tests were two-sided; *P*-values are shown in the figure.

Across the mated cohorts, attack declined between days 7 and 14, followed by a larger fraction retrieving at day 21 (Fig. 1c). At day 21, mated males also showed longer attack latency, more time in parental behavior, and a trend of shorter retrieval latency than controls (Fig. 1d–f). The unmated control males showed no detectable difference in their behavioral distributions across the four test days (Fig. 1c, left). Attack rate gradually increased with age as shown in a separate cohort of unmated males, further arguing against maturation alone accounting for the reduction in attack after mating (Fig. S1-1a).

We next followed individual males before and after mating to determine whether the population-level change reflected changes within animals. In this cohort, the number of males retrieving pups increased from 3 of 16 before mating to 11 of 16 at day 21, while the number attacking decreased from 9 to 3 (Fig. 1g and Fig. S1-1b,c). The higher retrieval rate in this repeatedly tested cohort suggests that repeated pup exposure might facilitate the transition after mating. To examine whether the extent of mating experience was associated with the later parental switch, we gave males repeated mating opportunities with successive females on two consecutive days until the males reached sexual satiety (Fig. 1h and Fig. S1-1d). Males in the zero-ejaculation group engaged in mounting and intromission but did not ejaculate. The fraction of males retrieving pups and parental time at day 21 showed a graded increase in relation to the number of ejaculations (Fig. 1i and Fig. S1-1e). Importantly, males going through investigation, mounting and intromission but not ejaculation showed no delayed transition to parental care, indicating that ejaculation is required for the transition. Together, these observations link prior mating experience to a later shift away from pup-directed aggression and toward parental care.

To identify neurons that could link mating to this later behavioral change, we examined *Esr2*-expressing neurons in the principal nucleus of the bed nucleus of the stria terminalis (BNSTpr), a population previously implicated in sexual satiety^9^. A greater fraction of BNST^Esr^^2^ neurons expressed *Fos* after ejaculation than after intromission without ejaculation (Fig. 1j–k). This difference linked recruitment of the population to the consummatory phase of mating.

## BNST^Esr^^2^ neurons are required for the mating-dependent parental transition

We first tested whether BNST^Esr^^2^ neurons are required for the behavioral transition after mating. We expressed Cre-dependent caspase in the BNSTpr of Esr2-Cre males to specifically ablate the BNST^Esr^^2^ neurons, while sparing the MPOA^Esr^^2^ neurons (Fig. S2-1a–c). We then allowed the males to mate, and tested their responses to pups three weeks later (Fig. 2a). Compared to controls, ablation strongly increased the rate of attack and reduced the emergence of pup retrieval (Fig. 2b–e). By contrast, BNST^Esr2^ ablation did not alter pup-directed behaviors in virgin males (Fig. 2f–j and Fig. S2-1d,e). Thus, BNST^Esr2^ neurons are required for the emergence of parental behavior and their contribution depends on the mating experience.

**Figure 2.**
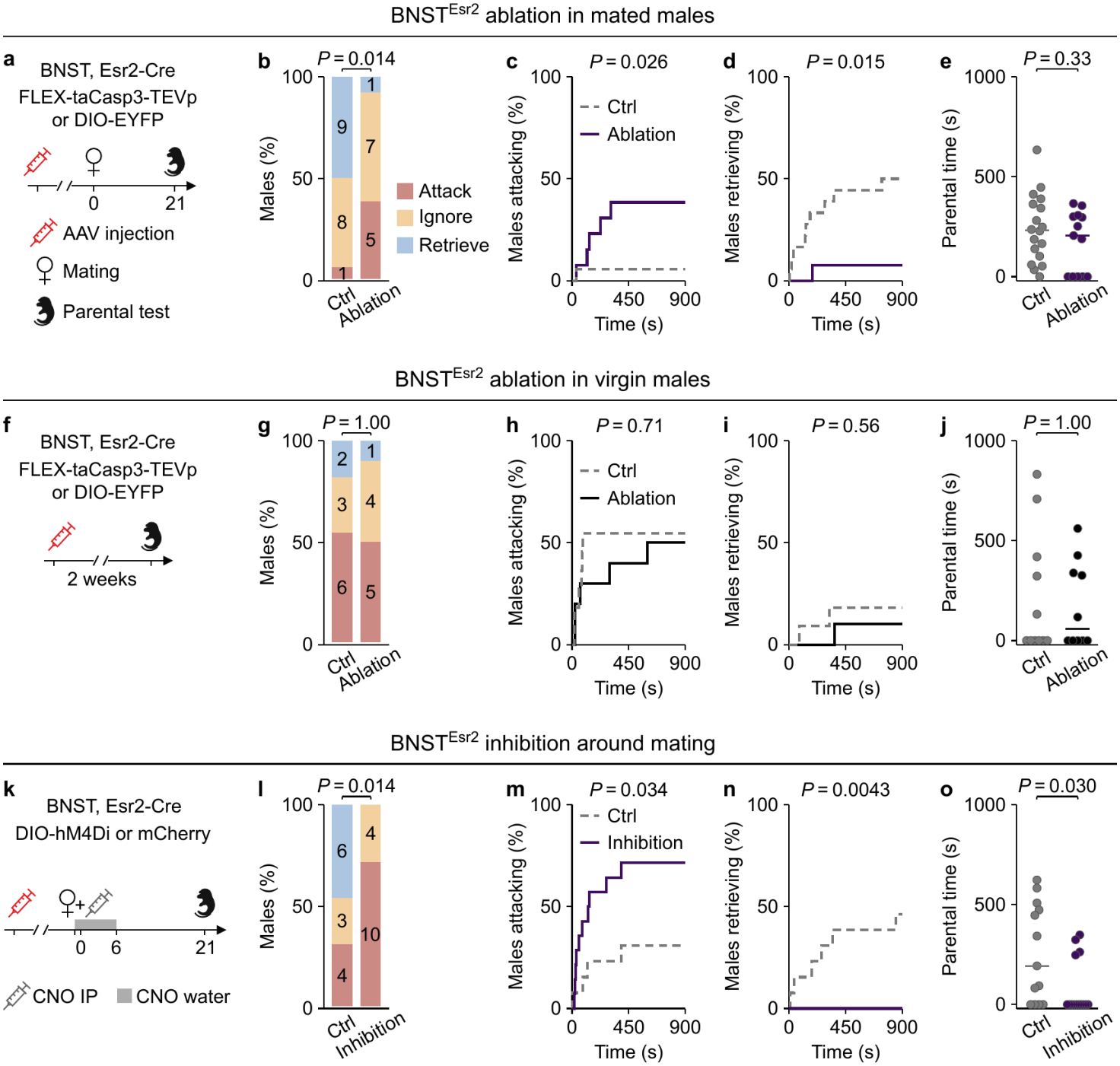
BNST^Esr2^ neurons are required for the mating-dependent parental transition. (a) Esr2-Cre males screened for pup attack received BNST injections of AAVs encoding Cre-dependent caspase-3 or EYFP (control), mated 2 weeks later, and were tested 21 days after mating. (b–e) Pup-directed behavioral categories (b), cumulative percentages of males attacking (c) or retrieving the first pup (d) in the 15-min tests, and parental time (e). Control/ablation n = 18/13 males. Numbers within bars in b, g and l indicate males in each category. Dots indicate individual males; lines indicate medians. (f–j) Corresponding design (f), behavioral categories (g), attack (h) and first-pup retrieval (i) curves, and parental time (j) in virgin males tested 2 weeks after viral injection without prescreening. Control/ablation n = 11/10 males. (k) Esr2-Cre males received BNST injections of AAVs encoding Cre-dependent hM4Di or mCherry (control). Clozapine N-oxide (CNO) was provided in drinking water from 24 h before mating through day 6 after mating, with an additional intraperitoneal injection (IP) after ejaculation. Males were tested on day 21. (l–o) Behavioral categories (l), attack (m) and first-pup retrieval (n) curves, and parental time (o) after inhibition around mating; control/inhibition n = 13/14 males. Statistics: Fisher–Freeman–Halton exact tests for b, g and l; log-rank tests for c, d, h, i, m and n; Wilcoxon rank-sum tests for e, j and o. Tests were two-sided. *P*-values are unadjusted and shown in the figure.

To test whether BNST^Esr2^ activity was required for the parental switch, we expressed an inhibitory DREADD in these neurons and inhibited them around the time of mating. Using a control cohort, we validated effective inactivation by showing that mated males continued to mount females when BNST^Esr2^ neurons were inhibited (Fig. S2-1f,g). We then tested the role of BNST^Esr2^ in delayed paternal transition by treating animals with clozapine N-oxide (CNO) 24 h before mating and through the first six days after mating to block any sustained BNST^Esr2^ activity induced by ejaculation (Fig. 2k). We assessed pup-directed behavior three weeks after mating. Inhibited males shifted toward attack and away from pup retrieval, with shorter attack latency, longer retrieval latency, and reduced parental time (Fig. 2l–o). These results support a requirement for BNST^Esr2^ activity within a window encompassing mating and the early postmating period for the later paternal transition.

## BNST^Esr2^ activation with substance P promotes paternal transition

We next asked whether activation of BNST^Esr2^ neurons could facilitate parental behavior. We began with acute activation to test whether driving this population is sufficient to promote care in virgin males (Fig. 3a). We first validated that BNST^Esr2^ activation significantly reduced mounting of receptive females in males by mimicking sexual satiety (Fig. S3-1a,b). We then found that acute activation significantly promoted retrieval by converting most of the males that had previously ignored pups, whereas the corresponding control cohort showed no comparable increase (Fig. 3b–c and Fig. S3-1c,d). These results suggest that acute BNST^Esr2^ activity facilitates parental responses.

**Figure 3.**
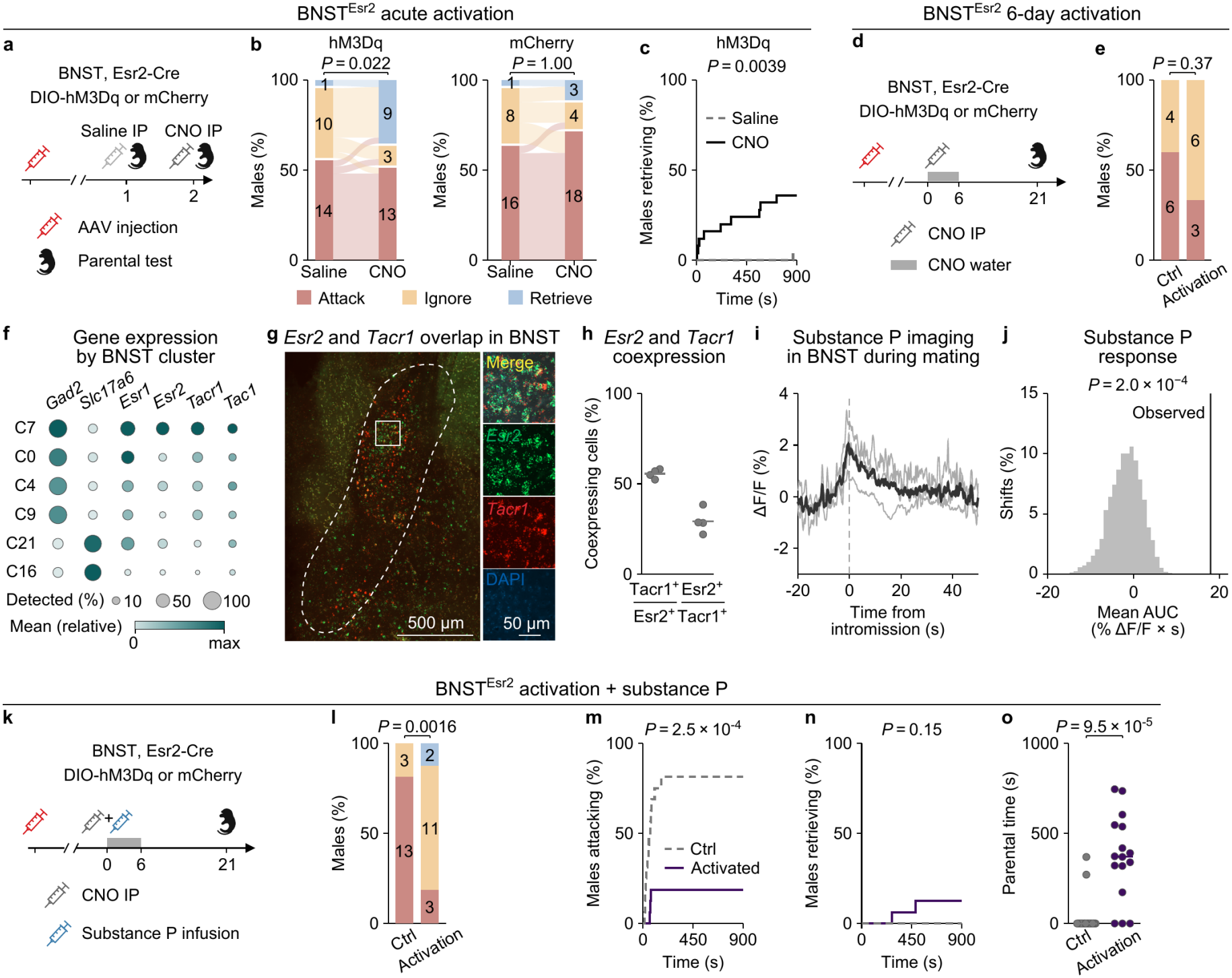
BNST^Esr2^ activation with substance P promotes a delayed parental transition. (a) Esr2-Cre virgin males expressing hM3Dq or mCherry in the BNSTpr were tested after saline on day 1 and 30 min after CNO (5 mg/kg, IP) on day 2. (b) Paired behavioral outcomes after saline and CNO in males expressing hM3Dq (left) or mCherry (right); n = 25 males per group tested in both sessions. Ribbons connect each male’s outcomes. CNO produced a greater shift toward retrieval in the hM3Dq group than in controls (*P* = 0.038). Numbers within bars in b, e and l indicate males in each category. (c) Cumulative percentages of hM3Dq-expressing males retrieving the first pup in the 15-min tests; the same 25 males as in b left. (d, e) Design (d) and day-21 behavior (e) after six-day BNST^Esr2^ activation. Males expressing hM3Dq or mCherry (control) were exposed to a female and allowed mounting and intromission without ejaculation, then received CNO by IP injection and in drinking water for six days; Control/activation n = 10/9 males. (f) Gene expression across six BNST neuronal clusters (16,437 nuclei from four virgin and four mated pools). Dot size indicates the percentage of nuclei with detectable transcripts; color indicates relative gene expression, with each gene scaled to its highest value across clusters. (g, h) Representative RNAscope labeling of *Esr2* (green) and *Tacr1* (red), with DAPI (blue), in the BNST (g), and percentages of Esr2^+^ cells expressing *Tacr1* and Tacr1^+^ cells expressing *Esr2* (h). Dots indicate individual males; lines indicate means (n = 4 virgin males). Cell counts were pooled across sampled sections for each male before calculating percentages. (i) BNST substance P sensor fluorescence aligned to intromission onset. Thin gray traces, means for individual males; black trace, mean across three males. (j) Distribution of mean fluorescence area under the curve (AUC) after shifting intromission times within each recording session (10,000 shifts). The vertical line shows the observed mean. AUC was measured from −5 to +10 s around intromission onset, relative to the −10 to −5 s baseline. (k) BNST^Esr2^ activation combined with local substance P infusion. Males expressed hM3Dq; controls expressed mCherry and received saline instead of substance P. Both groups were allowed intromission but without ejaculation, and then received CNO IP, followed by CNO in drinking water for six days. (l–o) Day-21 behavioral categories (l), cumulative percentages of males attacking (m) or retrieving the first pup (n) in the 15-min tests, and parental time (o); n = 16 males per group. Gray dashed curves and gray dots, controls; purple curves and dots, males receiving activation plus substance P. Dots indicate individual males; lines indicate medians. Statistics: Paired sign tests on ordered outcomes (attack < ignore < retrieve) within each group, and a Wilcoxon rank-sum test comparing behavioral change between groups for b; paired sign test for c; log-rank tests for m and n; Fisher–Freeman–Halton exact tests for e and l; Wilcoxon rank-sum test for o; session-level timing-shift test for j. Tests were two-sided.

Mating evokes BNST^Esr2^ activity that persists beyond the encounter^9^. We therefore asked whether prolonged activation of BNST^Esr2^ neurons could reproduce a delayed parental switch that outlasts the treatment period. In a separate cohort, we expressed hM3Dq in BNST^Esr2^ neurons, briefly exposed virgin males to females without ejaculation, and administered CNO over the following six days (Fig. 3d). Three weeks after treatment began, their behavior did not differ significantly from that of controls lacking hM3Dq (Fig. 3e and Fig. S3-1e,f). Thus, although acute activation facilitated parental behavior, prolonged activation of BNST^Esr2^ under the mock-mating regimen did not produce a lasting change three weeks later.

These findings led us to ask whether an additional mating-associated signal acts together with BNST^Esr2^ activity to establish a lasting behavioral change. To identify hormonal or neuropeptide signaling pathways that may be enriched in BNST^Esr2^, and to measure mating-associated changes in gene signatures in this circuit, we performed single-nucleus RNA sequencing of the BNST and MPOA in virgin males and males three weeks after mating. We compared our neuronal clusters with published *Esr1*-expressing cell types and the Allen whole-mouse-brain atlas to assess cell-type coverage and retain clusters from the target regions^31,32^ (Fig. S3-2a-j). We found that many *Esr2*-expressing neurons in the BNST also express *Tacr1*, which encodes the receptor for substance P, and validated this overlap using *in situ* hybridization (Fig. 3f–h). This enrichment was present in both virgin and mated males, and *Tacr1* expression itself was not altered by mating. Substance P released by BNST neurons promotes male sexual behavior by potentiating excitatory input to *Tacr1*-expressing neurons in the preoptic area^8^. Consistent with this action, MPOA substance P infusion shortened mounting latency (Fig. S3-3a). We suspected that substance P may also be released locally and act on the BNST^Esr2^ neurons. Indeed, fiber photometry using GRAB sensors^33^ showed substance P release in the BNST during mating (Fig. 3i,j and Fig. S3-3b–e), which may potentiate the BNST^Esr2^ neurons that co-express *Tacr1*.

We then combined the chemogenetic activation of BNST^Esr2^ with local infusion of substance P (Fig. 3k). The combined treatment suppressed mounting after CNO administration (Fig. S3-3f). Three weeks after treatment began, the combined manipulation shifted male behavior away from attack and facilitated parenting (Fig. 3l–o). Substance P infusion alone did not alter male behavior (Fig. S3-3g–j). The combined manipulation therefore induced a delayed transition in parental behavior in males without ejaculation. Together, these experiments identify BNST^Esr2^ neurons as a necessary component of the mating-dependent parental transition and show that their activation in males without ejaculation, combined with substance P infusion, facilitates paternal transition. We next asked how BNST^Esr2^ neurons engage downstream circuits controlling these behaviors.

## BNST^Esr1^ inhibition promotes the transition to parental behavior

Having established a critical role for BNST^Esr2^ neurons in the delayed transition to parental care, we next asked how this population engages downstream circuits controlling responses to pups. Prior work identified a reciprocally inhibitory connection between pro-infanticide BNST^Esr1^ neurons and pro-parenting MPOA^Esr1^ neurons in both sexes^19,34^, whose balance in activity governs pup-directed behavior. We therefore compared the expression of rapid primary response genes as an indirect readout of recent neuronal activity^35^ in BNST^Esr1+/Esr2−^ and MPOA^Esr1^ nuclei between virgin males and mated males three weeks after mating. Although no individual gene changed significantly in either population after correction for multiple testing, the activity-gene set showed a significant increase in expression in MPOA relative to BNST in mated males compared to virgins (Fig. 4a and Fig. S4-1a,b), indicating a shift toward the parental state. These changes were accompanied by lower expression of published estradiol-induced and high-hormone gene sets^31,36^ in an *Esr1*-rich MPOA cluster, with stronger decreases in clusters expressing more *Esr1* (Fig. S4-1c–f).

**Figure 4.**
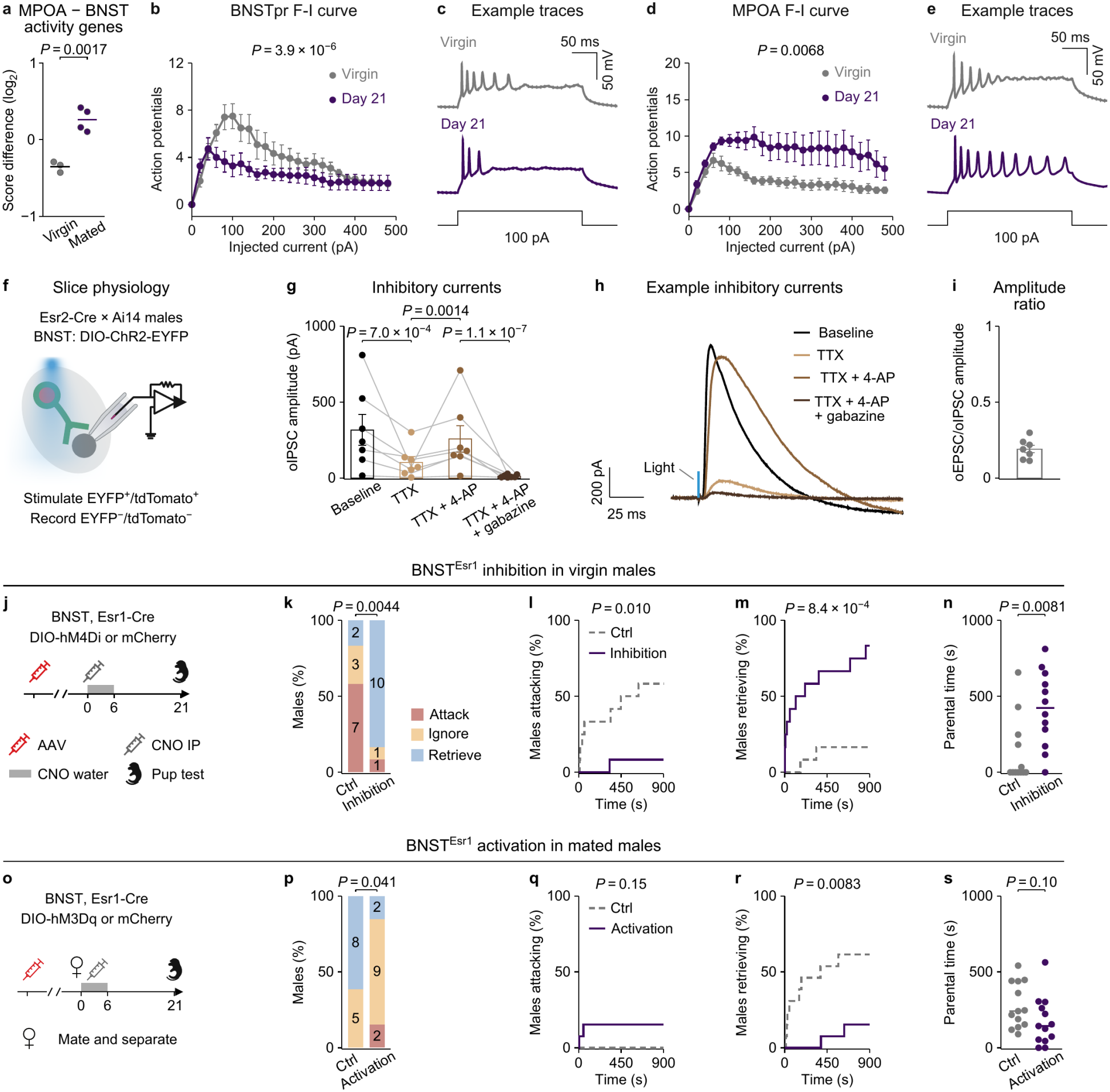
BNST^Esr1^ inhibition promotes a delayed parental transition. (a) Mean centered expression difference across 11 rapid primary response genes between MPOA^Esr1^ and BNST^Esr1+/Esr2−^ nuclei (MPOA minus BNST). Dots, independent pools of three males; lines, means; n = 3 pools of virgin males and 4 pools of day-21 mated males. (b–e) Current-evoked firing in putative BNST^Esr1+/Esr2−^ neurons (b, c) and MPOA^Esr1^ neurons (d, e) from virgin males that attacked pups and day-21 mated males that retrieved pups. Firing curves show mean ± SEM across cells (b, d); virgin/mated n = 12/11 cells in BNST and 12/13 in MPOA, from three males per group. (f) ChR2-assisted circuit mapping in Esr2-Cre;Ai14 males. ChR2-EYFP^+^/tdTomato^+^ BNST neurons are stimulated with blue light while recording from EYFP^−^/tdTomato^−^ neurons. (g, h) Optogenetically evoked inhibitory currents at 0 mV under baseline conditions, tetrodotoxin (TTX, 1 μM), TTX plus 4-aminopyridine (4-AP, 100 μM), and addition of gabazine (10 μM). Amplitudes in g are averaged within each mouse; connected dots indicate individual mice and bars indicate mean ± SEM (11 cells from 7 mice). Example traces are shown in h; blue marker, light onset. (i) Ratio of optogenetically evoked excitatory to inhibitory current amplitudes, recorded at −70 and 0 mV, respectively. Cell ratios were averaged within each mouse; dots indicate mice and bar indicates mean ± SEM (11 cells from 7 mice). (j) Six-day chemogenetic inhibition of BNST^Esr1^ neurons in virgin males expressing hM4Di or mCherry (control). CNO was administered by IP injection on day 0 and in drinking water through day 6; males were tested on day 21. (k–n) Day-21 behavioral categories (k), cumulative percentages of males attacking (l) or retrieving the first pup (m) in the 15-min tests, and parental time (n). n = 12 males per group. (o–s) Design (o), behavioral categories (p), attack (q) and first-pup retrieval (r) curves, and parental time (s) after six-day BNST^Esr1^ activation in mated males expressing hM3Dq or mCherry (control). CNO IP was given after ejaculation and female removal, followed by CNO in drinking water through day 6; males were tested on day 21 (n = 13 per group). Dots, individual males; lines, medians. Statistics: The fry gene-set test comparing the MPOA-minus-BNST expression difference between virgin and mated pools for a. Two-way repeated-measures ANOVA (group × current interaction) for b and d. Linear mixed-effects model of log amplitude with Holm correction across the three adjacent drug comparisons for g. Fisher–Freeman–Halton exact tests for k and p; log-rank tests for l, m, q and r; Wilcoxon rank-sum tests for n and s. Tests were two-sided.

We next asked whether the transition in paternal behavior involves changes in the intrinsic excitability of the BNST^Esr1^ and MPOA^Esr1^ populations. Because some BNST^Esr1^ neurons co-express *Esr2* and most BNSTpr neurons are also Esr1^+^, we selected tdTomato-negative neurons in Esr2-Cre;Ai14 to exclude the Esr2^+^ population while retaining enrichment for Esr1^+^ neurons (Fig. S4-2a–d). MPOA recordings targeted tdTomato-positive neurons in Esr1-Cre;Ai14 males. Whole-cell recordings showed lower current-evoked firing in putative BNST^Esr1+/Esr2−^ neurons and higher firing in MPOA^Esr1^ neurons in day-21 parental males than in virgins (Fig. 4b–e and Fig. S4-2e,f). These opposing changes are consistent with reduced infanticide and increased caregiving behavior at day 21 postmating. Recent work comparing fathers with continued female and pup exposure to virgin males reports the same opposing endpoint changes^19^. The convergence between relative changes in activity gene expression and shifts in intrinsic excitability supports a shift in BNST–MPOA balance accompanying the paternal transition.

The key question is how the neuronal populations activated by mating impact the BNST–MPOA balance. Activation of BNST^Esr1^ neurons promotes infanticide^19,34^, whereas acute activation of BNST^Esr2^ neurons facilitates paternal behavior (Fig. 3a–c), suggesting that the pro-infanticide effect is primarily mediated by BNST^Esr1+/Esr2−^ neurons. These opposing effects led us to ask whether the mating-responsive GABAergic BNST^Esr2^ population inhibits BNST^Esr1+/Esr2−^ neurons locally (Fig. 3f). Because mating naturally recruits BNST^Esr2^ neurons (Fig. 1j,k), their inhibition of BNST^Esr1+/Esr2−^ neurons could also explain the trend toward parenting one day after mating (Fig. 1b,c). To test this, we optogenetically stimulated BNST^Esr2^ neurons in acute slices and recorded synaptic responses in putative BNST^Esr1+/Esr2−^ neurons (Fig. 4f and Fig. S4-2d). Sodium channel antagonist tetrodotoxin reduced the light-evoked currents, addition of 4-aminopyridine, a potassium channel blocker, restored a substantial component, and the GABA_A_ receptor antagonist gabazine strongly suppressed the recovered response (Fig. 4g,h). This pharmacological profile supports a monosynaptic GABAergic connection from BNST^Esr2^ onto putative BNST^Esr1+/Esr2−^ neurons. Light-evoked inhibitory currents also exceeded excitatory currents in the recorded cells (Fig. 4i), indicating predominantly inhibitory input from the stimulated BNST^Esr2^ neurons. Together, these findings provide a direct synaptic route through which the mating-responsive BNST^Esr2^ population could reduce activity in the putative pro-infanticide BNST^Esr1+/Esr2−^ population.

If inhibition of BNST^Esr1^ neurons links BNST^Esr2^ recruitment to the parental transition, suppressing BNST^Esr1^ activity should also alter later pup-directed behavior. We expressed the inhibitory DREADD hM4Di in BNST^Esr1^ neurons in virgin males and administered CNO over six days without mating or exposure to females (Fig. 4j). In vivo extracellular recordings showed lower firing rates during CNO treatment and firing rates comparable to baseline on day 7 after CNO withdrawal on day 6 (Fig. S4-3a–c). Three weeks after treatment began, or approximately two weeks after it ended, inhibited males showed a strong shift toward parental behavior (Fig. 4k). They also had longer attack latencies, shorter retrieval latencies, and increased parental time (Fig. 4l–n). Thus, a limited period of BNST^Esr1^ suppression can initiate a delayed change in parental responses without mating, consistent with this population acting downstream of the mating-responsive BNST^Esr2^ neurons.

Conversely, if BNST^Esr2^ neurons promote the parental transition by suppressing BNST^Esr1^ neurons, activating the latter population after mating should block this transition. To test this, we activated BNST^Esr1^ neurons chemogenetically during the first six days after mating, beginning after ejaculation (Fig. 4o). In vivo extracellular recordings showed increased firing after CNO, and acute activation induced pup attack in fathers (Fig. S4-3d–f). At the parental test three weeks after mating, fewer activated males retrieved pups and more ignored them than controls, accompanied by longer retrieval latencies (Fig. 4p–s). Together, these complementary manipulations support a role for suppression of BNST^Esr1^ activity in the mating-dependent transition to parental behavior. Moreover, the 6-day inactivation of BNST^Esr1^ activity created a delayed change in behavior, long after the manipulation itself ended, suggesting that the circuit maintains the memory of the past activity to time its future readiness for paternal care.

## Discussion

Mating triggers a change in male behavior that appears only weeks later. We find that this process begins with BNST^Esr2^ neurons, a population that signals sexual satiety^9^, which are recruited by ejaculation and are required for the later transition to paternal care. Transient activation of this population combined with substance P infusion is sufficient to promote paternal behavior several weeks after it has ended. Transient suppression of their downstream target, BNST^Esr1^ neurons, produces the same delayed transition weeks after the conclusion of the suppression. Thus we identified a mnemonic circuit in which a short-lived experience triggers a transition to a new behavioral state weeks later. Such a mechanism allows a male to align paternal readiness with the birth of his own offspring, without requiring continued contact with the female or with pups^3,4^.

These findings connect two circuits that have been studied separately. BNST^Esr2^ neurons signal sexual satiety^9^ but also directly inhibit pro-infanticide BNST^Esr1^ neurons and shift the balance between BNST and MPOA activity. Sexual and parental behavior therefore share a circuit node, and the state that ends mating is the same state that begins the transition to parenting. The BNST^Esr2^ node is engaged by the consummatory act itself. Males that investigated, mounted or achieved intromission but did not ejaculate showed no later change in pup-directed behavior, and the fraction of males that became paternal increased with the number of ejaculations. The trigger is thus specific to ejaculation and graded by it, ensuring that the paternal transition only follows successful mating.

We show that substance P, a neuropeptide that promotes male sexual behavior^8^, is co-opted to promote paternal behavior. Combined BNST^Esr2^ activation and local substance P infusion promoted the later transition, whereas prolonged activation alone did not, supporting a model in which neuronal activity and peptidergic signaling act together. Substance P may therefore act on two different timescales. During mating, it is released from the BNST and promotes copulation by potentiating MPOA^Tacr1^ neurons^8^. Its local release may also act as a coincidence signal for the later parental transition. Given that mating-responsive BNST neurons also project directly to the MPOA^8^, it remains possible that this projection or other neuropeptides released by these neurons contribute to the delayed transition.

Whole-cell recordings reveal opposing shifts in intrinsic excitability, with reduction in putative BNST^Esr1+/Esr2−^ neurons and increase in MPOA^Esr1^ neurons at day 21 compared to virgins. Firing rate set points, long regarded as stable values that neurons defend^37,38^, can be reset by salient experience through slow homeostatic plasticity^39^. Related experience-dependent changes also reset synaptic set points^40^. It is therefore possible that the transient activity of BNST^Esr2^ neurons evoked by mating shifts the set points of the BNST^Esr1+/Esr2−^ and MPOA^Esr1^ populations over the following weeks, with paternal behavior emerging as activity approaches these new set points. The same opposing changes have been reported in fathers that were co-housed with females until after parturition^19^. A single mating followed by immediate separation is therefore sufficient to produce the excitability shift that accompanies the paternal state, without continued contact with the female or with pups.

In females, the hormonal events of pregnancy and parturition act on the MPOA to install maternal responsiveness^41–45^. Males undergo no comparable endocrine transition, yet estrogen-responsive gene sets change in *Esr1*-rich MPOA clusters after mating, and prolactin signaling is required for paternal behavior in male mice^20,21^. The two sexes may therefore recruit overlapping hormone-sensitive machinery to reach the same parental state but by different routes. Hormone signaling can itself track an interval of this kind: in seasonal mammals changes in hypothalamic deiodinase expression accompany the return to a long-day physiological state months after a switch to short days^46^. Alternatively, the delay may be carried by mechanisms independent of hormones, such as persistent epigenetic modification, which contributes to the weeks-long escalation of drug seeking after withdrawal^47^ and persistent remodeling of the maternal brain after reproductive experience^48^. A slower biochemical process could also set the interval, as with the recovery of dopamine synthesis that tracks the return of mating drive in the days after sexual satiety^49,50^. These mechanisms could involve machinery shared with females or provide a male-specific route to the paternal state. How an interval of weeks is measured remains an open question.

## Methods

### Animals

Wild-type C57BL/6J male and female mice (2–6 months old, The Jackson Laboratory, JAX 000664) were used for behavioral experiments. Cell-type-specific experiments used Esr1-Cre (JAX 017911) and Esr2-Cre (JAX 030158) lines. To visualize *Esr1*- and *Esr2*-expressing neurons, these lines were crossed with the Cre-dependent tdTomato reporter line Ai14 (JAX 007914). Reporter males were used for ablation, slice recordings, and substance P infusion as specified below. Males were typically assessed for baseline pup-directed behavior at approximately 60 days of age, whenever applicable, and tested after 70 days. Tissue for sequencing and in situ hybridization was collected at approximately 90 days. Mice were housed on a reversed 12-h light/dark cycle (lights off at 07:00) at 18–23 °C and 40–60% humidity, with *ad libitum* access to food and water. All procedures complied with the National Institutes of Health Guide for the Care and Use of Laboratory Animals and were approved by the Icahn School of Medicine at Mount Sinai Institutional Animal Care and Use Committee.

## Viral vectors

Addgene supplied AAV5-hSyn-DIO-hM4D(Gi)-mCherry (7 × 10^12^ vg/ml, 44362-AAV5), AAV5-hSyn-DIO-hM3D(Gq)-mCherry (7 × 10^12^ vg/ml, 44361-AAV5), AAV5-hSyn-DIO-mCherry (7 × 10^12^ vg/ml, 50459-AAV5), AAV5-EF1a-DIO-EYFP (1 × 10^13^ vg/ml, 27056-AAV5), AAV5-flex-taCasp3-TEVp (1 × 10^13^ vg/ml, 45580-AAV5), and AAV1-EF1a-DIO-hChR2(H134R)-EYFP (7 × 10^12^ vg/ml, 20298-AAV1). The substance P sensor AAV9-hSyn-SP1.0 (5 × 10^12^ vg/ml, PT-5591) was obtained as a packaged vector from BrainVTA.

## Drugs

Clozapine N-oxide (CNO, Tocris, Bio-Techne) was dissolved in DMSO (50 mg/ml) and diluted in sterile saline to approximately 1 mg/ml for intraperitoneal (IP) injection at 5 mg/kg. For six-day chemogenetic manipulations, males received one CNO injection followed by CNO in drinking water *ad libitum* (25 mg/l in 1% sucrose). The solution was replaced daily and intake recorded. Each mouse drank approximately 6–7 ml per day. Substance P (Sigma, S6883) was dissolved in sterile saline for intracranial infusion^8^.

## Stereotaxic surgery

Mice were anesthetized and secured in a stereotaxic frame (Kopf Instruments 940 or RWD Life Sciences 68804). Body temperature was maintained with a heating pad. Anteroposterior (AP) and mediolateral (ML) coordinates were measured from bregma and dorsoventral (DV) coordinates from the brain surface using the Paxinos and Franklin mouse brain atlas. The principal nucleus of the bed nucleus of the stria terminalis (BNSTpr) was targeted at AP −0.22 mm, ML ±0.85 mm, and DV −3.75 mm for viral injections and at DV −3.6 mm for optic fiber and −3.3 mm for cannula implantation. The medial preoptic area (MPOA) was targeted at AP 0 mm, ML ±0.30 mm, and DV −4.95 mm.

For viral injections, a glass capillary connected to a Nanoject III (Drummond Scientific) delivered 600 nl per side at 200 nl/min and remained in place for 5 min. Injections were bilateral for chemogenetics, cell ablation, and slice optogenetics, and unilateral in the right BNSTpr for fiber photometry.

Implants were placed above the target and secured to the skull with dental acrylic (Ortho-Jet, Lang Dental). When an implant followed a virus or sensor injection, it was placed one week later. For fiber photometry, an optical fiber cannula (RWD; Ø1.25 mm ceramic ferrule, 200 μm core, 0.5 NA, 4.5 mm in length) was implanted at DV −3.60 mm. For substance P infusion into the BNSTpr, bilateral guide cannulae (RWD; 26 G, 0.48 mm outer diameter, 1.8 mm center-to-center, 3.3 mm projection) were implanted at DV −3.30 mm; between infusions they were closed with a dummy cannula (RWD; 0.30 mm outer diameter, 0.5 mm projection) and a dust cap, and infusions were made through a bilateral internal cannula (RWD; 30 G, 0.30 mm outer diameter) that projected 0.5 mm beyond the guide, to DV −3.80 mm. For infusion into the MPOA, bilateral guide cannulae (RWD; 26 G, 0.48 mm outer diameter, 1.2 mm center-to-center, 4.2 mm projection) were implanted, and infusions were made through a bilateral internal cannula (RWD; 30 G, 0.30 mm outer diameter) projecting 0.5 mm beyond the guide. Mice were allowed to recover for at least one week.

## Behavioral assays

### Baseline assessment of pup-directed behavior

We assessed virgin males’ response towards pups to confirm comparable baseline behavior across the experimental and control groups. In some cohorts assessed before surgery, we used this classification to balance the proportions of attacking and non-attacking males across groups. In cohorts assessed after surgery, all males remained in their originally assigned groups. During this assessment, males were housed individually for at least 4 h in a fresh cage with a small amount of their own soiled bedding and no nesting material. One pup was introduced for up to 5 min and removed immediately upon attack. Males were classified as attacking or non-attacking. Unless otherwise specified, all subsequent tests used both attacking and non-attacking males. Males were tested with pups other than their own offspring. These pups were born to C57BL/6J breeding pairs in our colony and were 1–3 days old at testing. Any pup found injured or bleeding after an attack was euthanized immediately. No pup was used more than once in the same test.

### Pup-directed behavior assay

The assay was adapted from our previous work^17^. Before the behavioral assay, males were individually housed for one week in their home cages without cage changes. Cages were transported to the behavior room for habituation at least 4 h before testing. After 5 min of further habituation in the video recording box, two pups were introduced, one in each of the two corners farthest from the nest. The stimulus pups were as described above. The 15-min test began at the first contact with either pup and ended immediately if the male attacked. An overhead camera (Teledyne FLIR, BFS-U3-16S2M-CS) recorded behavior at 30 frames per second under dim red light.

### Preparation of receptive females

Females received 5 IU pregnant mare serum gonadotropin (PMSG, BioVendor) IP, followed 48 h later by 5 IU human chorionic gonadotropin (hCG, Sigma), each in 100 μl sterile saline to induce receptivity. Bedding soiled by a male was added to the female’s cage at the second injection, and these females were used for mating 6–8 h later.

### Mating

For a single mating episode, a receptive female was introduced into the male’s home cage and removed immediately after ejaculation. Unmated controls were housed individually without female exposure. For repeated mating until sexual satiety (Fig. 1h–i), a new female was introduced 30 min after each ejaculation and remained for up to 1 h. On days 0 and 1, females were presented repeatedly until the male failed to mount a new female within 30 min. Males were tested on day 21 and grouped according to whether they had no female exposure, female interaction without ejaculation, one ejaculation, or two or more ejaculations.

### Mock mating

During mock mating, we introduced a receptive female into a male’s home cage and allowed free interactions and mounting with intromission but no ejaculation. To prevent ejaculation, males were interrupted if an intromission was longer than 10 s. Males were allowed three intromissions and were subjected to subsequent procedures including IP injection and/or substance P infusion.

### Mounting assay

Males were housed individually and habituated to the test room for 4 h before a receptive female was introduced into each male’s home cage. In the 15-min assay used in the acute BNST^Esr2^ activation (Fig. S3-1b), the test began 30 min after saline or CNO injection and mounting was quantified. In the 5-min probe test, the pair was separated at the first mount and the male was scored as mounting or non-mounting. The probe test was run 30 min after ejaculation in the BNST^Esr2^ inhibition experiment (Fig. S2-1g) and on day 3 of the CNO treatment in the BNST^Esr2^ activation experiments (Fig. S3-3f). Mount latency was recorded in the MPOA substance P infusion experiment (Fig. S3-3a).

### Manual scoring

Videos were manually scored frame by frame using BORIS^51^ or an AI-assisted behavioral annotator^52,53^, unless otherwise noted in the automated scoring section. Attack included biting, head shaking while holding a pup, or overt aggression accompanied by tail rattling. Retrieval was scored if the male carried a pup to the nest or built a nest around it. Pup-directed nest building included gathering material around a pup or shaping the nest walls around pups in the nest. Males that neither attacked nor retrieved pups during the test were scored as “ignore”, although the males could still interact with the pups. Attack and first-pup retrieval latencies were measured from the first contact. Males without an attack or retrieval event were assigned 900 s for latency analysis. Parental time included pup grooming, crouching, or pup-directed nest building, with zero assigned to attackers.

### Automated scoring

We used V-TRACE^52^, a transformer-based model trained on manually annotated videos, to score parental time encompassing pup grooming, crouching, and pup-directed nest building. Agreement with manual labels was assessed in 53 videos from animals held out of training, per video and across all scored seconds (Fig. S1-1b). V-TRACE quantified the parental time for the longitudinal, repeated-mating, and acute BNST^Esr2^ activation cohorts (Figs. S1-1c,e and S3-1d). The first pup contact was marked manually. Predictions within the following 900 s were used without manual correction. Behavioral categories, latencies, and all other parental-time measures were scored manually.

## Cell ablation, chemogenetic manipulation, and intracranial infusion

### General design

Chemogenetic experiments used bilateral BNSTpr injections of AAVs encoding Cre-dependent hM3Dq, hM4Di, EYFP, or mCherry alone. Control males received the same CNO regimen as the corresponding experimental group. Unless otherwise specified, males were tested 21 days after mating or treatment onset and housed individually for the last seven days before the test. Viral expression and implant placement were verified histologically. Males with mistargeted expression or implants were excluded, as were males assigned to a mated cohort that failed to mate.

### Intracranial infusion

Before the infusion session, mice were habituated to handling and being connected to the syringes in mock infusions on three separate days, in which saline was delivered exactly as in a real infusion. Immediately after the male had achieved three intromissions during mock mating, BNSTpr guide cannulae were connected to two 1 μl Hamilton syringes through a 22 G port and polyurethane tubing (RWD; 0.61 mm inner diameter, 1.02 mm outer diameter), loaded with 200 nl of substance P (10 ng) or sterile saline per syringe, and infused into both hemispheres simultaneously at 200 nl/min using a dual syringe pump (Harvard Apparatus, Pump 11 Pico Plus Elite). The internal cannula was withdrawn immediately after the infusion, without reinserting the dummy cannula, and the male was returned to the female. Infusions into the MPOA were performed similarly.

### Ablation of BNST^Esr2^ neurons

Esr2-Cre;Ai14 males received bilateral injections of AAV5-flex-taCasp3-TEVp (Cre-dependent caspase-3) or AAV5-EF1a-DIO-EYFP (control). For the mated cohort including its control, only males that attacked a pup at the presurgical baseline assessment were used. Males mated two weeks after surgery and were tested 21 days after mating (Fig. 2a–e). Virgin males were tested two weeks after surgery without baseline assessment (Fig. 2f–j). Ablated males were included in behavioral analyses if their BNSTpr tdTomato-positive cell count was below 50% of the corresponding control mean (Fig. S2-1b–e).

### Inhibition of BNST^Esr2^ neurons during mating

Three weeks after surgery, we assessed baseline pup-directed behavior in Esr2-Cre males expressing hM4Di or mCherry (Fig. 2k–o). To inhibit BNST^Esr2^ neurons, CNO drinking water began 24 h before mating and continued through day 6 after mating. Males received an additional CNO IP injection immediately after ejaculation. In the validation cohort, mounting was tested 30 min after ejaculation (Fig. S2-1g).

### Acute activation of BNST^Esr2^ neurons

Esr2-Cre virgin males expressing hM3Dq or mCherry were housed individually for seven days before testing (Figs. 3a–c and S3-1c,d). Each male was tested 30 min after saline IP on day 1 and 30 min after CNO IP on day 2.

### Six-day activation of BNST^Esr2^ neurons

Three weeks after surgery, Esr2-Cre virgin males expressing hM3Dq or mCherry were assessed for baseline pup-directed behavior. To activate BNST^Esr2^ neurons, they received CNO IP injection followed by the six-day CNO regimen after mock mating (Figs. 3d,e and S3-1e,f).

### Six-day BNST^Esr2^ activation with substance P infusion

Viral injections and guide cannula implantation were performed in Esr2-Cre virgin males as described above (Fig. 3k–o). At least one week later, males were assessed for their baseline pup-directed behavior and habituated to mock infusions. During mock mating, the interaction was paused immediately after the third intromission, and hM3Dq-expressing males received substance P while mCherry-expressing controls received saline. Males then received CNO IP injections and were returned to their home cage with the intruder females, and mounting was monitored for another 10 min before females were eventually removed. CNO drinking water continued for six days. Mounting was also probed for 5 min as described above on day 3 (Fig. S3-3f).

### Substance P infusion

Esr2-Cre;Ai14 males received bilateral BNSTpr guide cannulae without viral injection (Fig. S3-3g–j). After one week, males were assessed for baseline pup-directed behavior and habituated as described above. Substance P or saline was infused after the third intromission without ejaculation, following mock mating. Pup-directed behavior was tested on day 21. In a separate validation cohort of Esr2-Cre;Ai14 virgin males, mounting latency was measured after infusion of substance P or saline into the MPOA, to confirm the facilitation of sexual behavior by substance P (Fig. S3-3a).

### Six-day inhibition of BNST^Esr1^ neurons

Three weeks after surgery, Esr1-Cre virgin males expressing hM4Di or mCherry were assessed for baseline pup-directed behavior. All males remained in their originally assigned groups and received CNO IP injection followed by the six-day CNO regimen without mating. Pup-directed behavior was tested on day 21 (Fig. 4j–n).

### Six-day activation of BNST^Esr1^ neurons after mating

Three weeks after surgery, Esr1-Cre males expressing hM3Dq or mCherry were assessed for baseline pup-directed behavior (Fig. 4o–s). The males received CNO IP injection followed by the six-day CNO regimen immediately after ejaculation and female removal. For acute behavioral validation of BNST^Esr1^ activation, a separate cohort of five fathers selected for pup retrieval were retested after CNO IP injection (Fig. S4-3f).

## Fiber photometry

The substance P sensor was injected unilaterally into the right BNSTpr, and an optical fiber was implanted above it as described above. Recordings began three weeks later. Fluorescence was recorded with a multichannel fiber photometry system (RWD, R821/FR-21) at 60 frames/s, with 410 nm and 470 nm excitation interleaved (5 μW and 15 μW LED power, respectively) to give 30 Hz sampling rate per channel. The 410 nm channel was used as the isosbestic reference.

Each recording began with a baseline period without any intruder. After approximately 3 min, a receptive female was introduced, and recording continued through mounting and intromission until shortly after ejaculation. The behavior video was synchronized to the photometry trace using TTL pulses. Behavioral events including sniffing, mounting, intromission, and ejaculation were annotated manually (Figs. 3i,j and S3-3b–e).

The running baseline for each channel was its 8th percentile within a 120-s window. After baseline subtraction, the 410-nm signal was fitted to the 470-nm signal using robust linear regression. The residual was divided by the 470-nm running baseline, expressed as percent ΔF/F, and smoothed with a 0.75-s Gaussian filter. Traces were aligned to intromission or mounting onset and averaged first within each male and then across males. Signed area under the curve (AUC) was calculated relative to the mean from −10 to −5 s, over −5 to +10 s for intromission and −5 to +5 s for mounting. For statistics, all events in a session were shifted together by a randomly chosen offset of 10–40 s in either direction 10,000 times. The group mean AUC was compared with the resulting distribution using a two-sided test (Figs. 3i,j and S3-3b–e).

## In vivo extracellular electrophysiology

Recordings were made in Esr1-Cre males expressing hM3Dq or hM4Di in the BNSTpr, injected as described above. In both experiments the probe was advanced at 15° from the vertical from AP −0.22 mm and ML 1.65 mm to a depth of 4.75 mm, placing the recording sites in the BNSTpr, and signals were acquired at 25 kHz with an Intan RHD system (Intan Technologies) and synchronized to video by TTL pulses. Voltage signals were high-pass filtered and sorted with Kilosort 3^54^, and spike clusters were manually curated in the Phy GUI^55^ to merge spikes from the same units and exclude noise and poorly isolated units. Curation criteria differed between the two experiments and are given below.

### Longitudinal recordings spanning six-day BNST^Esr1^ inhibition

Three weeks after viral injection, an hM4Di-expressing male was chronically implanted with a 64-channel self-assembled ultraflexible microelectrode array^56,57^ (Fig. S4-3a–c). The mouse recovered for one week and was then habituated to a dummy headstage for 3 days. Recordings were performed in a baseline session before CNO administration, on days 1, 3, and 5 of the six-day CNO regimen, and on day 7, one day after CNO withdrawal. Each session lasted 30 min and was recorded in the freely moving male in his home cage. After the experiment, the recording site, with any segment of the probe still present in the brain, was recovered histologically. After spike sorting using Kilosort, automated curation retained units with at least 600 spikes per session, a signal-to-noise ratio of at least 5, a presence ratio of at least 0.9, an amplitude cutoff of at most 0.1, and an estimated refractory-period false-positive fraction of at most 0.2. The units were then manually curated. Each recording session was sorted independently.

### Head-fixed recording during acute BNST^Esr1^ activation

Three weeks after viral injection, a cranial window was made over the BNSTpr in an hM3Dq-expressing male. The male remained awake throughout the recordings. During recording, a 64-channel acute silicon probe (Cambridge Neurotech, H3) was advanced into the BNSTpr with a micromanipulator (PatchStar, Scientifica). Probe depth was measured from the pial surface.

After the probe was lowered into position and left to settle for at least 10 min, we recorded continuously for 30 min after the animal received a CNO or saline IP injection. Spikes were sorted using Kilosort and clusters were curated manually. For each unit, firing rate was computed in 10-s bins and averaged within the 0–5 min and 25–30 min windows after the injection (Fig. S4-3e).

## Slice physiology

### Slice preparation

Mice were deeply anesthetized with isoflurane and rapidly decapitated. Brains were removed and 350-μm-thick coronal slices containing the BNSTpr or MPOA were cut on a Leica VT1000S vibratome in ice-cold, oxygenated (95% O_2_/5% CO_2_) sucrose-based cutting solution containing (in mM) 233.7 sucrose, 26 NaHCO_3_, 3 KCl, 8 MgCl_2_, 0.5 CaCl_2_, 20 glucose, and 0.4 ascorbic acid, as described previously^34,58–61^. Slices were allowed to equilibrate in artificial cerebrospinal fluid (ACSF) at room temperature for about 1 h and were then transferred to a recording chamber held at 31 °C and perfused at 1.5 ml/min with oxygenated ACSF containing (in mM) 117 NaCl, 4.7 KCl, 1.2 MgSO_4_, 2.5 CaCl_2_, 1.2 NaH_2_PO_4_, 24.9 NaHCO_3_, and 11.5 glucose.

### Whole-cell patch-clamp recordings

Putative BNST^Esr1+/Esr2−^ neurons were targeted as tdTomato-negative cells in the BNSTpr of Esr2-Cre;Ai14 males. MPOA^Esr1^ neurons were targeted as tdTomato-positive cells in Esr1-Cre;Ai14 males. Cells were visualized with an upright epifluorescence microscope (Olympus BX50WI) and a 40× water-immersion objective. Signals were recorded through 2–4 MΩ borosilicate electrodes using a MultiClamp 700B amplifier, filtered at 2 kHz and digitized at 20 kHz with pClamp 10. Series resistance was monitored throughout recording. Cells were excluded if series resistance exceeded 20 MΩ or changed by more than 20%. The recording protocol included a 10-mV liquid junction potential correction. The voltage-clamp internal solution contained (in mM) 120 cesium methanesulfonate, 5 NaCl, 10 HEPES, 1.1 EGTA, 4 Mg-ATP, and 0.3 Na-GTP. The current-clamp internal solution contained (in mM) 124 K-gluconate, 10 HEPES, 10 phosphocreatine di(Tris), 0.2 EGTA, 4 Mg-ATP, and 0.3 Na-GTP. Both solutions were adjusted to pH 7.3 and 290–295 mOsm.

## ChR2-assisted circuit mapping

Slices were prepared three weeks after bilateral BNSTpr injection of Cre-dependent ChR2-EYFP in virgin Esr2-Cre;Ai14 males. Recordings targeted EYFP-negative, tdTomato-negative neurons surrounded by ChR2-expressing processes (Fig. 4f–i). Light pulses (473 nm, 50 ms, 20 mW/mm², Prizmatix) were delivered through the objective at 0.1 Hz, with ten sweeps per cell per condition. Excitatory and inhibitory postsynaptic currents were recorded in the same cell at −70 and 0 mV, respectively. Inhibitory currents were recorded at baseline, after tetrodotoxin (1 μM), after addition of 4-aminopyridine (100 μM) to test for direct terminal input^62^, and after addition of gabazine (10 μM) to test GABA_A_ receptor contribution. Peak amplitude was measured relative to baseline from the mean of ten sweeps in Clampfit 10. Cell-level amplitudes and excitatory-to-inhibitory amplitude ratios were averaged within each mouse.

### Intrinsic excitability (Figs. 4b–e and S4-2e,f)

Current-clamp recordings targeted putative BNST^Esr1+/Esr2−^ neurons and MPOA^Esr1^ neurons from virgin males that attacked pups and males that retrieved pups 21–22 days after mating. In both groups, the pup-directed behavior test was performed 24 h before slice preparation. Spikes were counted manually during 250-ms steps from 0 to 480 pA in 20-pA increments. Input resistance was taken from the membrane measurements recorded for each cell. F–I (frequency–current) gain was calculated as the difference in spike count between 60 and 20 pA, scaled to 100 pA. Rheobase was the lowest current that evoked a spike. For the first spike at rheobase, threshold was the first crossing of 20 mV/ms on the rising phase of a spike that peaked above −20 mV. Spike amplitude and half-width were measured on this first spike. Afterhyperpolarization amplitude was the minimum voltage after the peak minus threshold, measured within 30 ms and ending earlier at current offset or the next spike threshold.

## mRNA in situ hybridization

Fresh-frozen sections were processed with the RNAscope Multiplex Fluorescent v2 assay, following standard procedures (Advanced Cell Diagnostics, Bio-Techne). Slides were baked at 60 °C for 30 min, post-fixed in 4% PFA for 15 min, dehydrated in graded ethanol, and treated with hydrogen peroxide for 10 min. After 5 min of target retrieval and 30 min of Protease III treatment at 40 °C, probes were hybridized for 2 h at 40 °C. Channels were amplified and developed sequentially with TSA Vivid fluorophores (1:1,000). Sections were mounted with DAPI. Probes were Mm-Fos-C1 (316921), Mm-Esr1-C3 (478201-C3), Mm-Esr2-C2 (316121-C2), Mm-Tacr1-C3 (428781-C3), and Mm-Rbfox3 (313311).

## Histology and imaging

Mice were deeply anesthetized and perfused transcardially with PBS followed by 4% paraformaldehyde (PFA) in PBS. Brains were post-fixed overnight at 4 °C, cut into 40-μm coronal sections on a vibratome (Leica, VT1000 S), and collected in four series. Native mCherry, EYFP, and tdTomato fluorescence was used to verify expression and implant placement. For RNAscope, brains were collected immediately after sacrifice, embedded in OCT, frozen on dry ice, and stored at −80 °C. For mating-induced *Fos*, brains were collected 30 min after ejaculation or after three intromissions without ejaculation (Fig. 1j,k). Coronal cryosections (16 μm) were collected in eight series on Superfrost Plus slides and stored at −80 °C. Single optical planes were acquired on a Zeiss LSM 780 on an Axio Imager 2 stand, with a Fluar 5×/0.25 objective for overview scans and a Plan-Apochromat 20×/0.8 objective for quantification, using the 405, 488, 561, and 633 nm laser lines. RNAscope sections, and a subset of the sections used to verify implant placement, were acquired as tiled images on a confocal microscope (5×/0.25 overview, 20×/0.8 quantification) or a Zeiss Axio Imager.M2 widefield microscope (20×/0.8, Axiocam 807, 0.225 μm/pixel). Acquisition settings were held constant within imaging sessions.

## Cell counting

Nuclei were segmented using DAPI fluorescence with the nuclei model in Cellpose v3.1.0^63,64^. The segmentation diameter was approximately 12 μm, and cell-probability thresholds were calibrated against manually marked cells for each cohort. Nuclear masks were expanded without overlap to capture cytoplasmic signal. After local background subtraction, a cell was positive if its mean signal or the fraction of its area above an Otsu threshold exceeded a marker-specific cutoff. Cutoffs were fitted against cells labeled in Fiji^65^ by maximizing Youden’s J statistic, with correction for image background.

Mating-induced *Fos* (Fig. 1j,k) and *Esr2* and *Tacr1* coexpression (Fig. 3g,h) were analyzed in all BNSTpr sections. *Esr1*/*Esr2*/*Rbfox3* triple labeling (Fig. S4-2a–c) was analyzed in the center section of BNSTpr. For *Esr2* and *Tacr1* coexpression, analysis was restricted to Rbfox3^+^ neurons (Fig. 3h). For ablation efficiency (Fig. S2-1b–e), tdTomato^+^ cells were counted manually in all BNSTpr sections per mouse. In the MPOA, tdTomato^+^ cells were segmented from native fluorescence using the Cellpose cyto3 model and filtered by area. Automated counts were validated against independent manual quantifications.

## Single-nucleus RNA sequencing

### Sample collection

Brains from virgin males that attacked pups and day-21 mated males that retrieved pups were collected for single-nucleus RNA sequencing (snRNA-seq). In both groups, pup-directed behavior was tested approximately 24 hours before the dissection. Brains were snap-frozen in liquid nitrogen and stored at −80 °C. BNST and MPOA tissue was collected by bilateral micropunching in a cryostat (Leica, CM3050 S) at −20 °C. MPOA punches were 2 mm in diameter from bregma +0.26 to +0.02 mm and 1.5 mm from +0.02 to −0.22 mm. BNST punches were 1.5 mm from −0.02 to −0.22 mm and 2 mm from −0.22 to −0.34 mm^66^. Each library pooled tissue from three males (88–94 days old) of the same time point and brain region. Virgin and mated pools were processed together in paired batches. Of four pools prepared per region and condition, one virgin MPOA pool failed quality control, leaving eight BNST and seven MPOA pools.

### Nuclei isolation and library preparation

Frozen punches were dissociated at 4 °C in extraction buffer containing 0.1% Triton X-100, BSA, and RNase inhibitor using published protocols^66,67^. The tissue was triturated 30 times with a 1 ml Rainin tip and left to stand for 5 min; this cycle was repeated three times. The suspension was passed 2–3 times through a 26-gauge needle, washed twice at 600g for 10 min, and filtered through a 35-μm strainer. DAPI-positive nuclei were sorted on a BD FACSymphony S6 with a 100-μm nozzle and 23 psi sheath pressure. Libraries were prepared using the 10x Genomics Chromium GEM-X Universal 3′ Gene Expression v4 kit, with 25% of cDNA used for library construction and dual TT Set A indexes. Libraries were pooled in equimolar amounts and sequenced on a NovaSeq X 25B flow cell (Admera Health) with 28- and 90-base paired-end reads and two 10-base index reads.

### Clustering and regional annotation

Sequencing reads were processed using Cell Ranger v10.1.0 against the mouse GRCm39-2024-A reference genome, including intronic reads, yielding 266,318 nuclei across 15 libraries. BNST and MPOA datasets were analyzed separately using Seurat v5.5.1. Putative doublets were identified using scDblFinder and excluded from neuronal analyses. Cell types were annotated using canonical markers. Neuronal nuclei were clustered using the Louvain algorithm at a resolution of 0.2, yielding 26 BNST and 27 MPOA clusters, and visualized by UMAP (Fig. S3-2a–f). Neuronal nuclei with detectable *Esr1* expression (at least one UMI) were assigned to the male reference cell type with the highest expression correlation across approximately 440 marker genes^31^. Assignments required a correlation at or above the fifth percentile for reference nuclei of that type. A type was considered present if it contained at least 50 confidently assigned nuclei overall and at least five in each of five or more pools (Fig. S3-2g,h). Neuronal nuclei were also mapped to the Allen whole-mouse-brain atlas^32^ using cell_type_mapper v1.7.4 without regional restriction. For subsequent region-specific analyses, BNST clusters were retained if their predominant atlas subclass was a BNST type, whereas MPOA clusters with hypothalamic identities were retained (Fig. S3-2i,j). For Fig. 3f, expression was normalized by unique molecular identifier count and scaled to each gene’s maximum across the six retained BNST clusters. Regional retention was compared between groups by an unpaired t-test on per-pool percentages (Fig. S3-2i,j).

### Gene-set analysis

Counts were aggregated within each pool and neuronal population. Of 19 rapid primary response genes^35^, the 11 detected in both populations (*Fos*, *Btg2*, *Egr1*, *Junb*, *Gadd45g*, *Egr3*, *Nr4a1*, *Arc*, *Npas4*, *Dusp1*, and *Ppp1r15a*) were analyzed. For these genes, the normalized log expression was centered for each gene across pools. The difference between MPOA^Esr1^ and BNST^Esr1+/Esr2−^ expression (MPOA minus BNST) was calculated for each gene within each of the seven matched pool pairs and compared between virgin and mated groups using the fry gene-set test (Figs. 4a and S4-1a,b). Published estradiol-regulated and hormone-related gene sets^31,36^ were tested with fry, with Benjamini–Hochberg correction across the 8 MPOA and 12 BNST comparisons separately (Fig. S4-1c). Gene-level changes were tested with edgeR quasi-likelihood tests (Fig. S4-1d). Across 18 retained MPOA clusters, the median percentage of nuclei with detectable *Esr1* across pools was correlated with the mean standardized change in each gene set using Spearman’s correlation and 9,999 permutations (Fig. S4-1e,f).

## Statistics and reproducibility

Analyses used Python (SciPy and statsmodels), MATLAB, GraphPad Prism, and R (edgeR and limma). The statistical tests, units for comparisons, *P* values, and applicable multiple-comparison corrections are presented with each test.

Sample sizes were based on previous experiments without a formal power calculation. Males were randomly assigned to experimental and control groups before testing and balanced for baseline pup-directed behavior as virgins wherever applicable. Behavioral videos and histological images were coded, scored blind to group, and decoded after scoring.

Coexpression percentages in Fig. 3h and mouse-averaged excitatory-to-inhibitory current ratios in Fig. 4i are descriptive.

## Data availability

Data will be made available upon publication.

## Code availability

Code will be made available upon publication.

## Acknowledgements

We thank D. Lin and G. Stuber for the Esr1-Cre and Esr2-Cre mouse lines, respectively; E. Macosko for advice on nuclei isolation; S. Hao, T. Law, and S. Resad for help with snRNA-seq; D. Lin, N. Shah, Y. Li, P. Slesinger, H. Morishita, P. O’Neill, H. Li, T.-J. Chen, and J. Wang for advice on experiments; and M. Kwak for discussion and assistance. We thank the Flow Cytometry CoRE (RRID:SCR_027701) and the Microscopy and Advanced Bioimaging CoRE (RRID:SCR_027237) at the Icahn School of Medicine at Mount Sinai for their support. Computing resources for automated behavioral scoring were provided by the High Performance Research Computing core facility at Virginia Commonwealth University.

## Author contributions

H.Z.W. conceived and supervised the project. H.Z.W., J.Y., and N.Y. designed the experiments and analyzed the data. J.Y. collected the data for all experiments except those performed by Y.C. and S.G. J.C., M.L., H.M., R.Y., and M.C. assisted J.Y. with data collection. Y.C. set up the fiber photometry system, performed a subset of the surgeries for substance P photometry, and contributed to data analysis. Y.C. performed extracellular recordings for chemogenetic validation, while J.Y. and J.C. verified electrode placement histologically and analyzed the recordings with Y.C. S.G. performed whole-cell patch-clamp recordings and circuit mapping and analyzed the data under G.W.H.’s supervision. I.M. and G.D.S. contributed to the design of the snRNA-seq experiment, and C.X. contributed to the analysis of the snRNA-seq data. Y.Y. and Y.L. provided the substance P sensor. Y.F. provided the probe for chronic electrophysiological recordings. G.-W.Z. performed automated behavioral analysis. H.Z.W. wrote the manuscript with input from all authors.

---

**Supplementary Figure 1-1.**
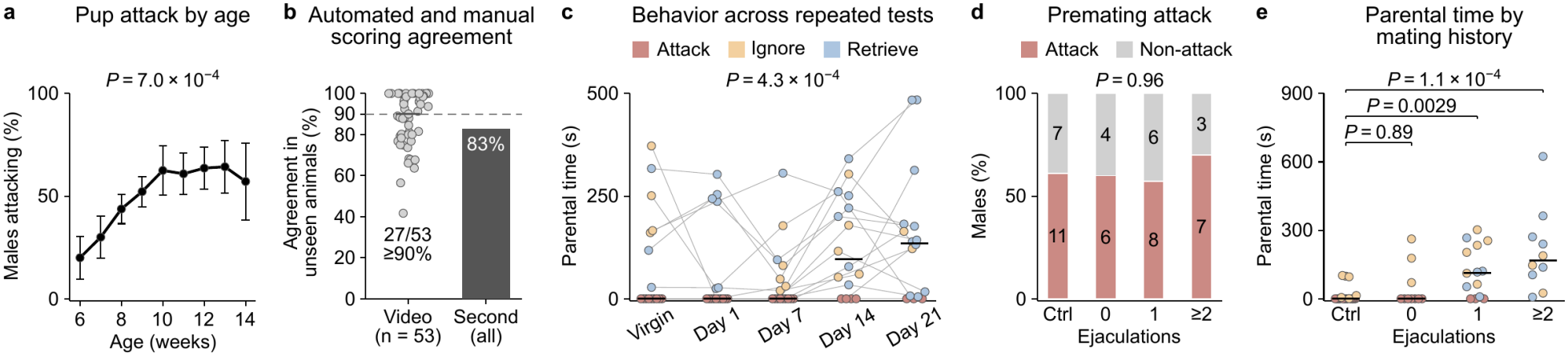
Age and mating-history controls for paternal behavior. (a) Percentage of virgin males attacking pups during screening at 6–14 weeks of age (n = 15, 20, 48, 46, 16, 23, 22, 14 and 7, respectively). Error bars show binomial standard errors. Screening lasted up to 5 min and ended immediately upon attack. (b) Agreement between manual and automated parental-behavior scoring from animals unseen by the V-TRACE model. Dots, individual videos; horizontal line, median; bar, agreement across all scored seconds. (c) Parental time before mating and 1, 7, 14 and 21 days afterward in the same 16 males shown in Fig. 1g. Dots: individual males; horizontal lines, medians. (d) Premating attack/non-attack distributions in groups subsequently classified by mating history: unmated controls (Ctrl, n = 18), no ejaculation (n = 10), one ejaculation (n = 14), or ≥2 ejaculations (n = 10). Numbers within bars indicate males. (e) Parental time on day 21 in the groups shown in d, following the repeated-mating schedule in Fig. 1h. Statistics: Logistic regression of attack on age (likelihood-ratio test) for a; Friedman test for c; Fisher–Freeman–Halton exact test for d; two-sided Wilcoxon rank-sum tests with Holm correction across the three comparisons with unmated controls for e.

**Supplementary Figure 2-1.**
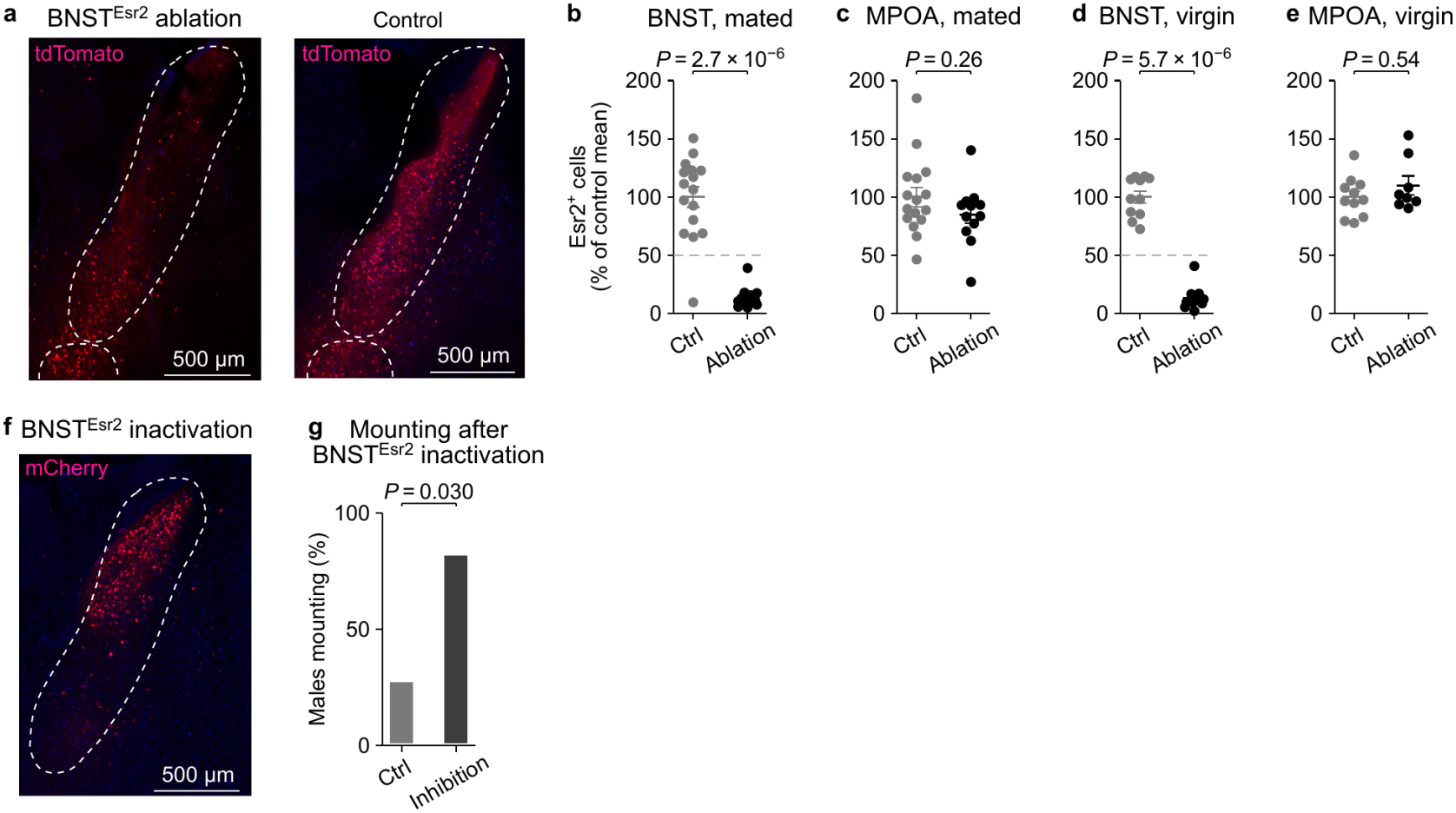
**Histology and mating controls for BNST^Esr2^ manipulations.**(a) Representative tdTomato labeling in the BNSTpr of Esr2-Cre;Ai14 males after injection of Cre-dependent caspase-3 (ablation) or EYFP (control). (b, c) Esr2^+^ cell measurements in the BNST (b) and MPOA (c) of the mated cohort in Fig. 2a–e, expressed as a percentage of the control mean for each region. Control/ablation n = 16/13 males in b and 16/12 in c. In b–e, dots: individual males; horizontal lines and error bars: mean ± SEM. Only ablation males with fewer than 50% (dashed lines) of the control mean BNST cell count were included in the behavioral analysis. (d, e) Corresponding measurements in the virgin cohort in Fig. 2f–j. Control/ablation n = 11/10 males in d and 11/8 in e. (f) Representative mCherry expression in the BNST following injection of virus encoding hM4Di-mCherry in Esr2-Cre males, accompanying Fig. 2k–o. Dashed outlines in a and f indicate BNST boundaries. (g) Percentage of males mounting after CNO administration and tested 30 min after ejaculation in the BNST^Esr2^ inhibition experiment (n = 11 per group). Statistics: Two-sided Wilcoxon rank-sum tests for b–e; two-sided Fisher’s exact test for g.

**Supplementary Figure 3-1.**
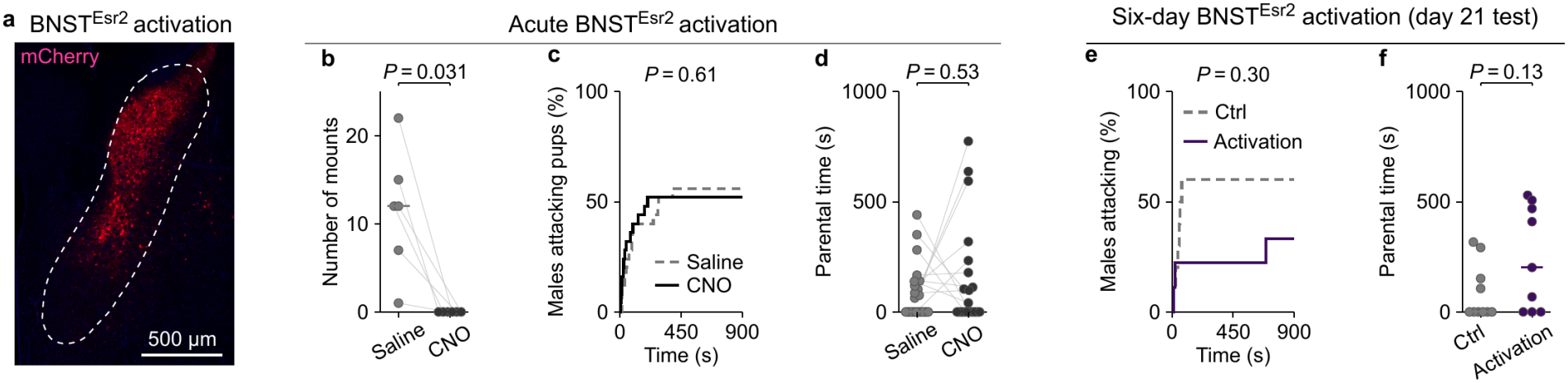
**Histology and behavioral controls for BNST^Esr2^ activation.**(a) Representative mCherry expression in the BNSTpr of an Esr2-Cre male expressing hM3Dq-mCherry. (b) Number of mounts during a 15-min test with an estrous female, 30 min after saline on day 1 or CNO IP on day 2 (n = 6 males). Dots in b, d and f indicate individual males; horizontal lines indicate medians. Connecting lines in b and d link measurements from the same male. (c, d) Cumulative percentages of males attacking pups (c) and parental time (d) after saline or CNO in the 25 males shown in Fig. 3a–c. Tests lasted up to 15 min; attacking males were assigned zero parental time. (e, f) Cumulative percentages of males attacking pups (e) and parental time (f) on day 21 after six-day BNST^Esr2^ activation, accompanying Fig. 3d, e. Control/activation n = 10/9 males. Statistics: Paired Wilcoxon signed-rank tests for b and d; paired sign test for c; log-rank test for e; Wilcoxon rank-sum test for f. Tests were two-sided.

**Supplementary Figure 3-2.**
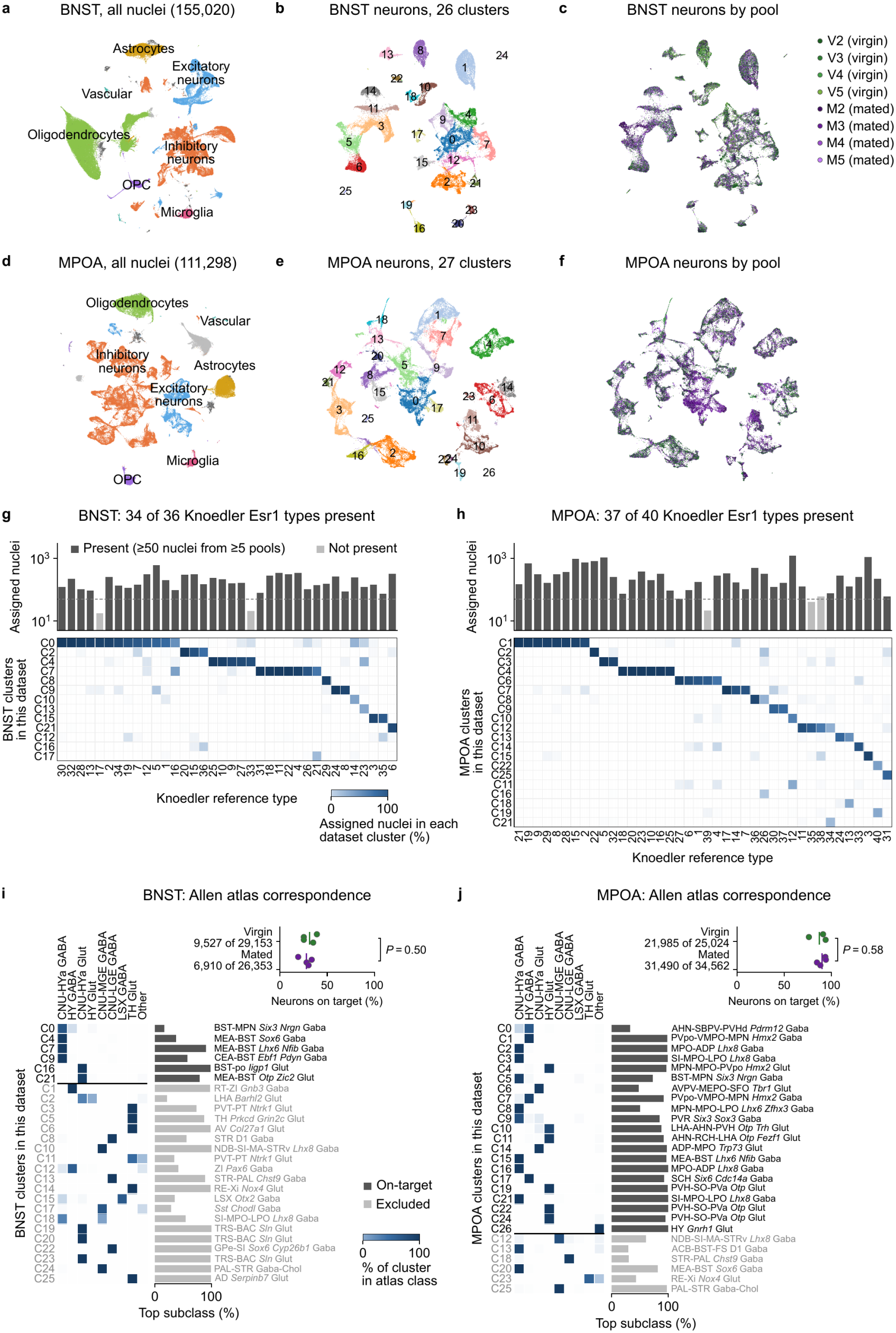
Cell-type coverage and regional identity of the BNST and MPOA snRNA-seq datasets. (a–f) UMAPs of BNST (a–c) and MPOA (d–f) nuclei from virgin and mated males. All nuclei are colored by broad cell class (a, d); neuronal nuclei are colored by cluster (b, e) or sample pool (c, f). Gray, unlabeled groups are unresolved or doublet-rich nuclei. OPC, oligodendrocyte precursor cells. Each pool contained tissue from three males; BNST, four pools per group; MPOA, three virgin and four mated pools. Green shades, virgin pools; purple shades, mated pools. (g, h) Correspondence of *Esr1*-expressing BNST (g) and MPOA (h) nuclei to reference cell types reported by Knoedler et al. (2022). Each upper bar counts nuclei from this dataset confidently assigned to that reference type. Dark gray indicates types meeting the presence criterion: at least 50 confidently assigned nuclei and at least five nuclei in each of at least five pools. Light gray indicates types below this criterion. Dashed line, 50 nuclei. For each reference type, heatmaps show the percentage of the nuclei carrying that reference-type label belonging to each cluster in this dataset. Only clusters containing at least 20% of the nuclei assigned to any one reference type are displayed. (i, j) Correspondence of BNST (i) and MPOA (j) neuronal clusters to the Allen whole-mouse-brain atlas (Yao et al., 2023). Heatmaps show, for each cluster in this dataset, the percentage of nuclei assigned to each Allen atlas class, labeled above the heatmap. Horizontal bars show the percentage of nuclei in that same cluster assigned to its most common Allen atlas subclass. Dark gray bars indicate retained clusters; light gray bars indicate excluded clusters. BNST retained clusters whose most common subclass was a BNST type; MPOA retained all hypothalamic clusters. Insets (top right) show the percentage of neuronal nuclei in retained clusters. Dots, individual pools; lines, group means. Numbers give retained/total neuronal nuclei per group. Two-sided unpaired Student’s t-tests on pool percentages.

**Supplementary Figure 3-3.**
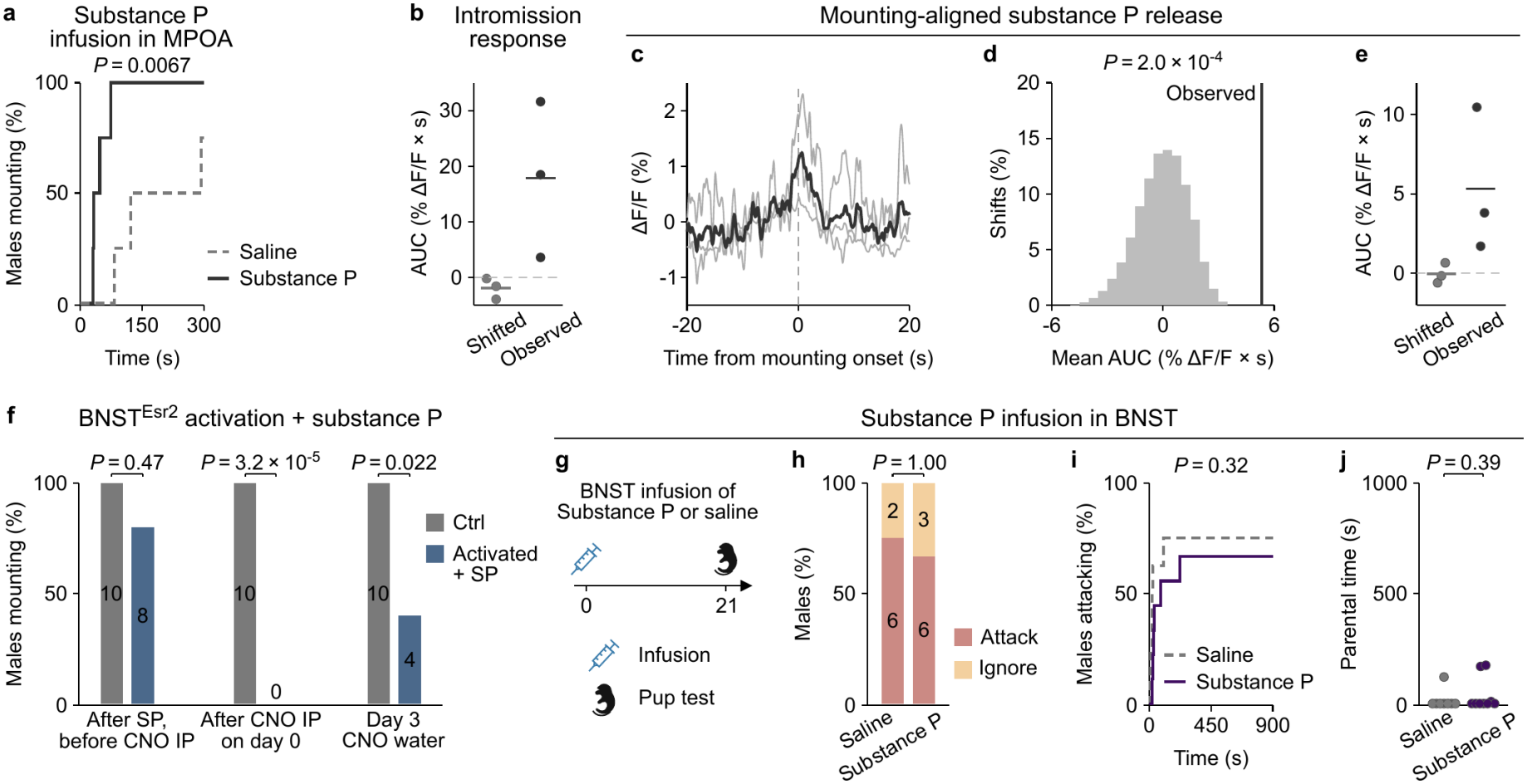
Substance P signals during mating and behavioral effects of substance P infusion. (a) Cumulative percentages of males mounting after saline or substance P infusion into the MPOA (n = 4 per group). (b) Observed and timing-shifted intromission responses in the three males shown in Fig. 3i, j. Fluorescence area under the curve (AUC) was measured from −5 to +10 s around intromission onset, relative to the −10 to −5 s baseline. Shifted values are each male’s mean across 10,000 shifts. In b and e, dots indicate individual males and horizontal lines indicate means. (c) BNST substance P sensor fluorescence aligned to mounting onset (32 events across four sessions in three males). Thin gray traces, means for individual males; black trace, mean across males. (d, e) Distribution of mean mounting-response AUC after shifting mounting times within each recording session (10,000 shifts; d), and observed and timing-shifted AUC for each male (e). The vertical line in d shows the observed mean. AUC was measured from −5 to +5 s around mounting onset, relative to the −10 to −5 s baseline. (f) Percentages of males mounting at the indicated stages of BNST^Esr2^ activation combined with substance P infusion (n = 10 per group). Males expressed hM3Dq and received substance P infusion; controls expressed mCherry and received saline. Both groups received CNO IP after mock mating, followed by CNO in drinking water, as in Fig. 3k. (g–j) Design (g), day-21 pup-directed behavior (h), cumulative percentages of males attacking pups (i), and parental time (j) after substance P or saline infusion into the BNST on day 0. Saline/substance P n = 8/9 virgin males. Pup tests lasted up to 15 min; no males retrieved. In j, dots indicate individual males and horizontal lines indicate medians. Statistics: Log-rank tests for a and i. Session-level timing-shift test for d. Fisher’s exact tests with Holm correction across the three stages for f. Fisher–Freeman–Halton exact test for h. Wilcoxon rank-sum test for j. Tests were two-sided.

**Supplementary Figure 4-1.**
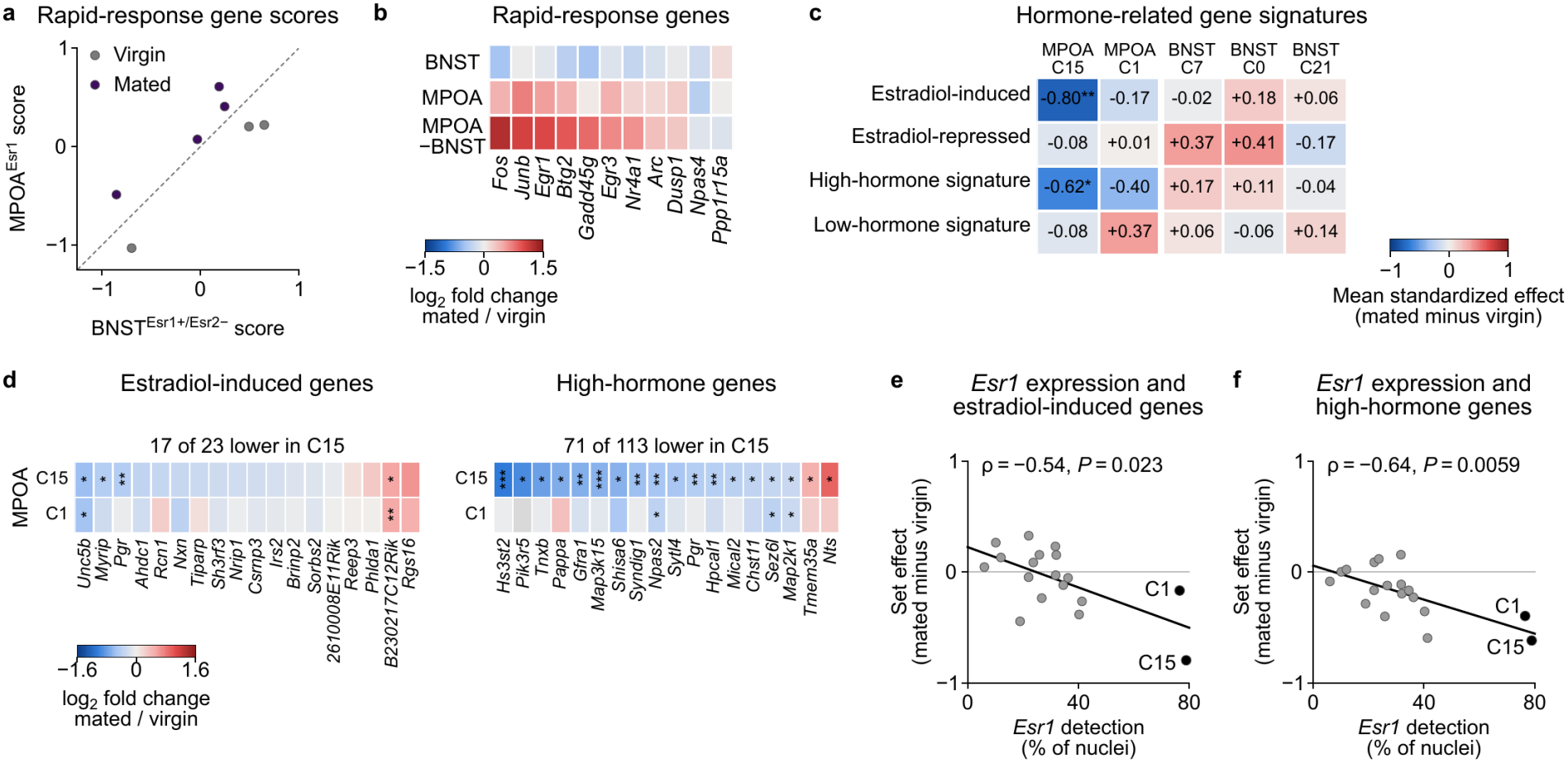
**Rapid-response and hormone-related gene expression in BNST and MPOA.**(a) Rapid primary response gene scores in BNST^Esr1+/Esr2−^ and MPOA^Esr1^ nuclei from matched sample pools. Scores summarize normalized log expression of 11 genes, after subtracting each gene’s average across pools. Dots, pools of three males (three virgin and four day-21 mated pools); dashed line, equal scores. (b) Mated-versus-virgin log_2_ fold changes for the same genes in each population, and the difference in expression changes between regions (MPOA minus BNST). The BNST estimate used four virgin and four mated pools. The MPOA estimate and the between-region comparison used the three virgin and four mated pools available in both regions. (c) Changes in published estradiol-regulated and hormone-related gene sets in the indicated neuronal clusters (Gegenhuber et al., 2022; Knoedler et al., 2022). Colors and numbers show the average standardized change across each set. Each gene’s change is scaled relative to its estimated variability before averaging. Positive values indicate higher expression in mated males. (d) Individual gene changes in MPOA C15 and C1 for the estradiol-induced and high-hormone sets. Each heatmap displays the 18 genes with the smallest C15 *P* values, ordered by their C15 log₂ fold changes. Gray, not tested. Counts above each heatmap indicate how many tested genes in each set had lower expression after mating in C15. (e, f) Relationship between *Esr1* detection and the estradiol-induced (e) or high-hormone (f) gene-set change across the 18 retained MPOA clusters analyzed. Each dot is one cluster; C15 and C1 are highlighted in black. *Esr1* detection is the percentage of nuclei expressing *Esr1*, summarized by the median across pools. The y-axis uses the same standardized gene-set measure as c. Lines, least-squares fits. Statistics: Two-sided fry gene-set tests with Benjamini–Hochberg correction across eight MPOA and 12 BNST comparisons separately for c (\**q* < 0.10, \*\**q* < 0.01). Gene-level edgeR quasi-likelihood tests for d (\**P* < 0.05, \*\**P* < 0.01, \*\*\**P* < 0.001); these *P* values are uncorrected and no gene passed genome-wide correction. Spearman correlations with two-sided permutation tests for e and f.

**Supplementary Figure 4-2.**
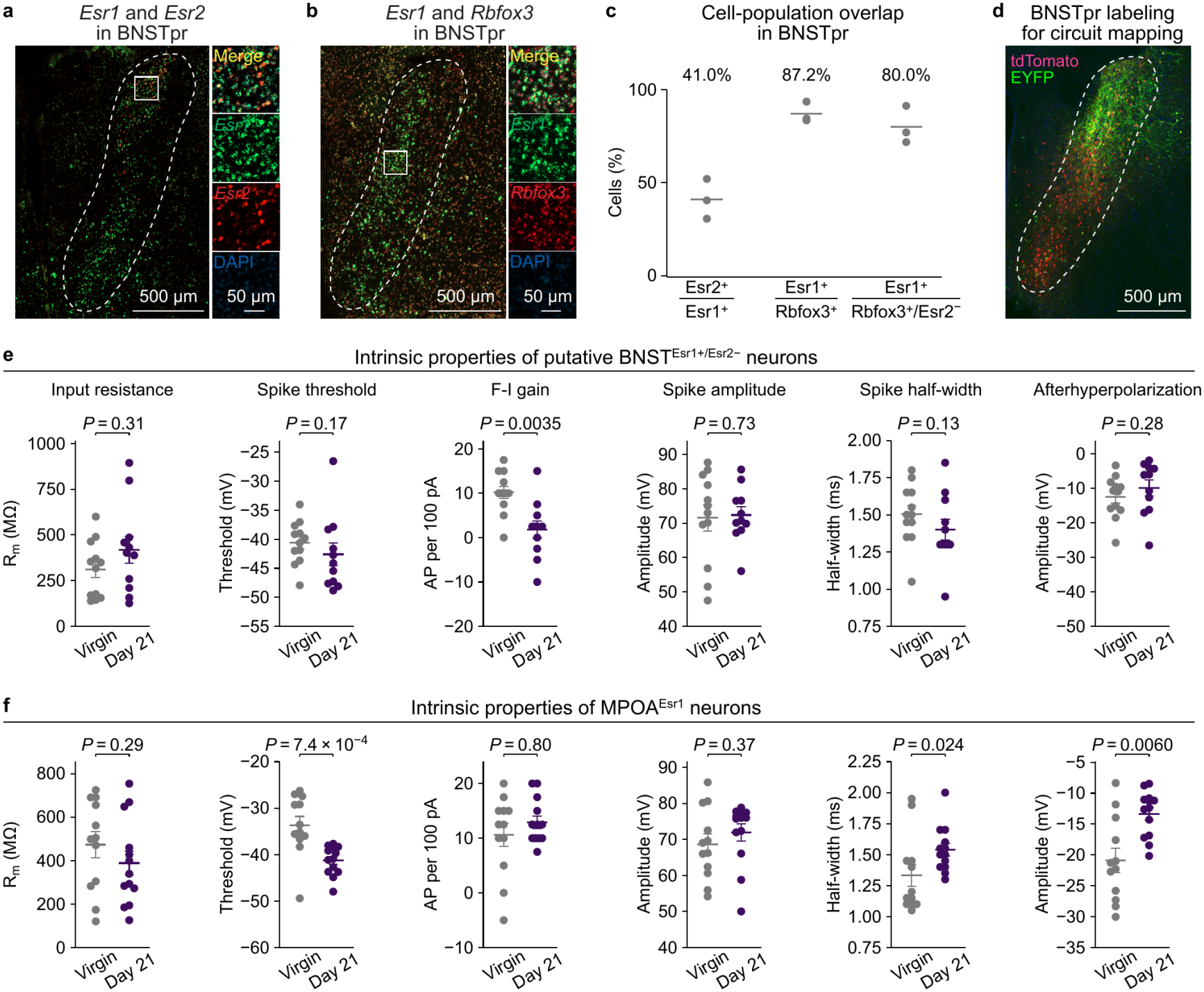
**Cell labeling and intrinsic membrane properties in BNST and MPOA.**(a, b) Representative RNAscope labeling of *Esr1* (green) with *Esr2* (a, red) or *Rbfox3* (b, red) in the BNSTpr; DAPI, blue. *Rbfox3* encodes NeuN. Dashed outlines in a, b and d indicate BNSTpr boundaries. Boxes mark the enlarged insets. (c) Percentages of Esr1^+^ cells expressing *Esr2*, Rbfox3^+^ neurons expressing *Esr1*, and Rbfox3^+^/Esr2^−^ neurons expressing *Esr1*, from left to right. Dots, individual males (n = 3 males); lines and numbers, means. (d) Representative EYFP and tdTomato labeling in the BNSTpr for the circuit-mapping experiment in Fig. 4f. Esr2-Cre;Ai14 mice received an AAV-DIO-ChR2-EYFP injection into the BNSTpr. (e, f) Intrinsic properties of putative BNST^Esr1+/Esr2−^ neurons (e) and MPOA^Esr1^ neurons (f) from the cells contributing to Fig. 4b–e. Virgin/day-21 mated n = 12/11 cells in e and 12/13 in f, from three males per group in each region. Dots, cells; lines and error bars, mean ± SEM. Statistics: Two-sided Wilcoxon rank-sum tests on cells for e and f.

**Supplementary Figure 4-3.**
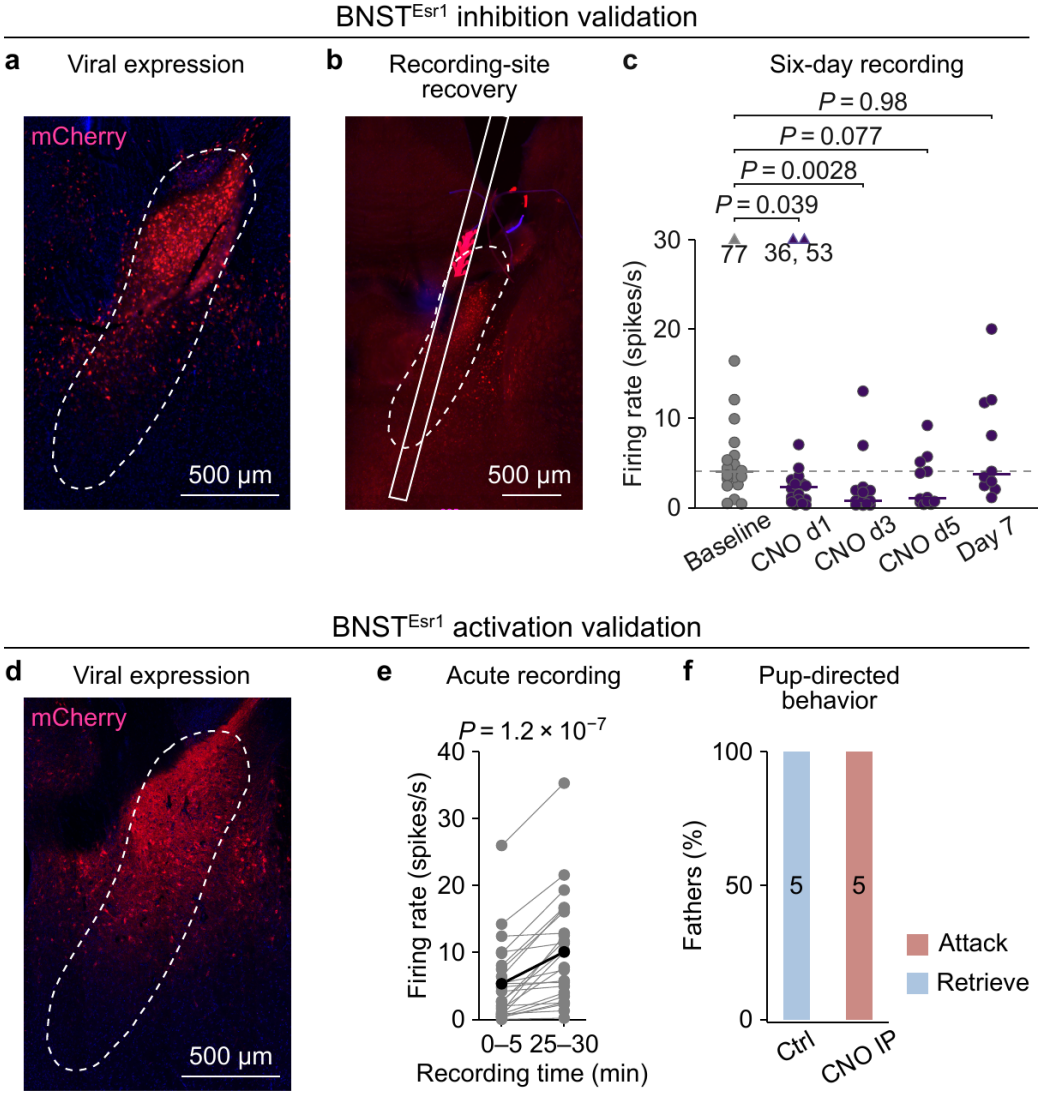
Validation of BNST^Esr1^ inhibition and activation. (a) Representative mCherry expression after BNSTpr injection of an AAV encoding hM4Di-mCherry in Esr1-Cre males. Dashed outlines in a, b and d, BNSTpr. Scale bars, 500 µm. (b) Recording-site recovery in the BNSTpr, with a segment of the recording probe visible. White outline, electrode track. (c) Extracellular recordings showing firing rate before CNO (Baseline), during six-day CNO treatment (days 1, 3 and 5), and after day-6 withdrawal (day 7) in one male. Dots, recorded units (n = 20, 18, 14, 12 and 10, respectively); horizontal lines, medians; dashed line, baseline median. Triangles mark values above 30 spikes/s, with their values indicated. (d) Representative mCherry expression after BNSTpr injection of an AAV encoding hM3Dq-mCherry in Esr1-Cre males. (e) Extracellular firing rates in the 0–5 and 25–30 min recording windows after CNO IP injection during acute BNST^Esr1^ activation. Gray lines connect measurements from the same unit (n = 24). The black line connects the means. (f) Pup-directed behavior of five fathers selected for pup retrieval at screening (Ctrl) and tested after CNO IP during BNST^Esr1^ activation. Numbers within bars indicate males. Statistics: Two-sided Wilcoxon rank-sum comparisons with baseline for c. Two-sided exact Wilcoxon signed-rank test for e (*W* = 0, *P* = 1.2 × 10^−7^).

